# Aligning great ape vocal repertoires with large language models reveals a shared code

**DOI:** 10.64898/2026.12.02.769195

**Authors:** Emanuele Rossi, Alban Lemasson, Florence Levréro, Roberta Salmi, Sumir Keenan, Adi Behar Medrano, Mélissa Berthet, Josep Call, Isabelle Dautriche, Cédric Girard-Buttoz, Nicolas Mathevon, Olivier Pietquin, Lucie Ravaux, Robin J. Ryder, Ambre Salis, Philippe Schlenker, Emanuele Rodolà, Maël M. Leroux, Emmanuel Chemla

## Abstract

Great apes last shared a common ancestor about 16 million years ago and have since diverged in ecology, social life and anatomy, but how similar their vocal communication has remained is unknown. Answering this requires comparing calls across species, yet each repertoire has been described in its own terms, with names and units that rarely line up. We introduce a scalable approach in which large language models distil decades of field research into evidence-backed descriptions of each call’s context of use and acoustic form, then score the similarity of every pair of calls. Applied to bonobos, chimpanzees, gorillas and orangutans, it yields a standardised database of their 80 call types, released as an interactive atlas. Descriptions and similarity scores agree with expert judgement, and acoustic scores with recordings. We find that calls of different species used in closely matching contexts sound alike up to four times more often than chance, and that a shared core of six call types recurs in all four apes, from laughter-like panting in play to screams under attack and very high-pitched calls of infants in distress. Requiring no recordings, the approach opens comparative vocal research to any species with a published repertoire.

## 1 Introduction

How communication evolves has been a central question in behavioural biology since Darwin (Darwin, 1872), and remains one of the hardest to answer: vocal behaviour leaves no fossil record, so its history must be read from the signals of living species. Closely related species that have since diverged in how they live offer a natural test. Bonobos, chimpanzees, gorillas and orangutans last shared a common ancestor some 16 million years ago (Kumar et al., 2022), and have since diverged in ecology, social life and anatomy, from the tolerant, female-centred communities of bonobos to the largely solitary lives of orangutans (Figure 1a; Furuichi, 2011; Wich et al., 2009). Has their vocal communication diverged with them, or have parts of it endured? Two lines of theory point in opposite directions. Vocal signals are shaped by habitat, social organisation and the senses of their receivers, so they might be expected to change as species adapt to new ecological and social demands (Morton, 1975; Endler, 1992; Bradbury and Vehrencamp, 2011; Brenowitz and Beecher, 2023). Yet vocal production is also constrained (Fitch and Hauser, 2003; Seyfarth and Cheney, 2010): the caller’s motivational state shapes the structure of its calls in similar ways across mammals (Morton, 1977; Owren and Rendall, 1997, 2001; Briefer, 2012), so parts of vocal communication may have been conserved, or repeatedly reinvented, across deep evolutionary time.

**Figure 1:**
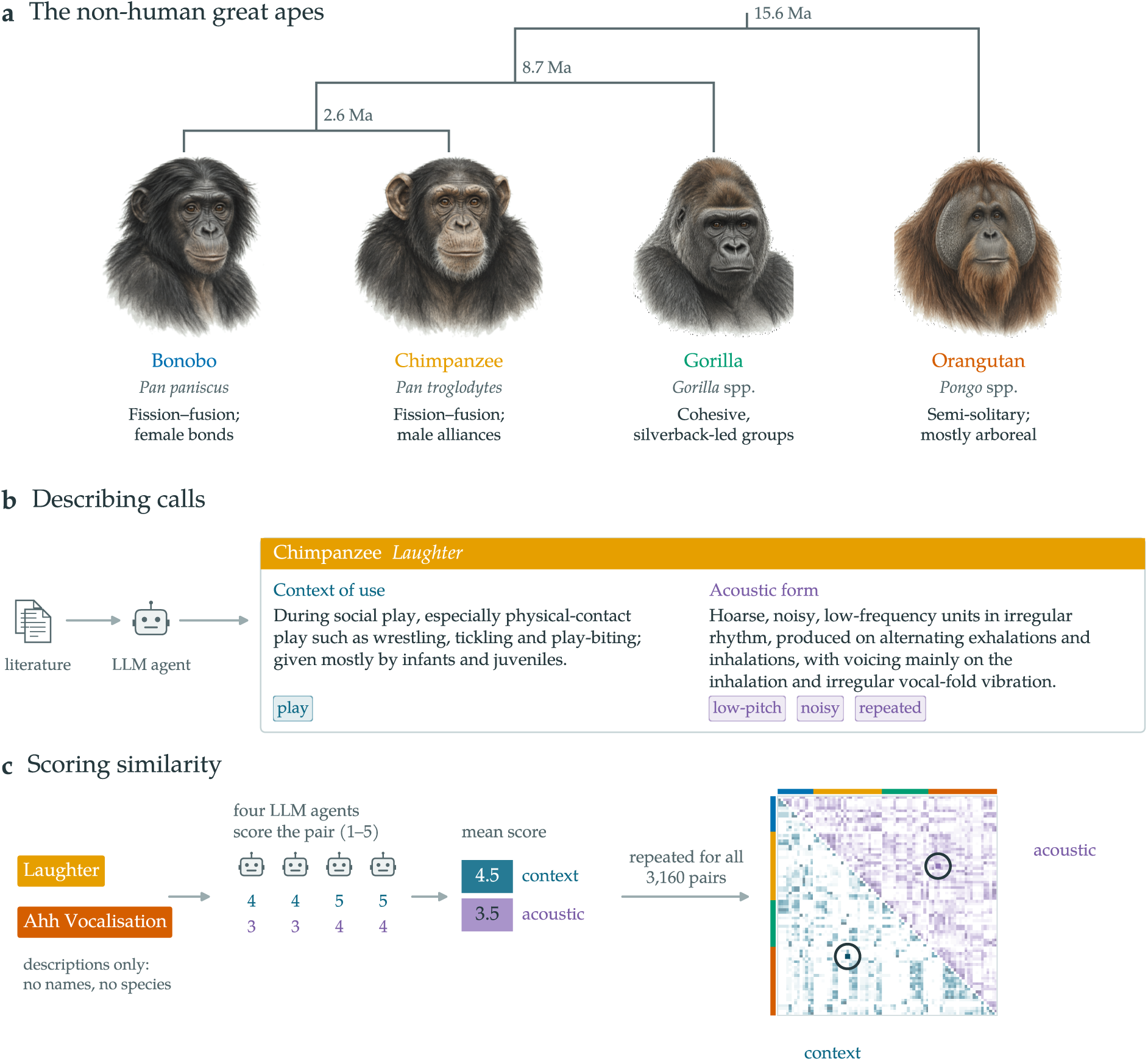
From published repertoires to comparable calls. (a) The non-human great apes, with the time since each split in millions of years (Ma) (Kumar et al., 2022). (b) An LLM agent describes the context of use and the acoustic form of each call type from the literature and tags them with keywords, here for chimpanzee *Laughter*. (c) Four LLM agents rate the similarity of every pair of calls from these descriptions alone, from 1 (not at all similar) to 5 (very similar), yielding one context and one acoustic similarity matrix.

Comparative work has long pursued such questions. Early studies described and compared the vocal repertoires of chimpanzees, gorillas, orangutans and gibbons (Marler and Tenaza, 1977), or of bonobos and chimpanzees (de Waal, 1988), and later analyses related the acoustic structure of primate calls to body size and motivational context (Hauser, 1993). Single call types have since been traced across species, revealing for instance the shared origins of laughter-like play vocalisations in great apes and humans (Davila Ross et al., 2009; De Gregorio et al., 2026), and the evolution of long-distance calls (Wich and Nunn, 2002) and female copulation calls (Pradhan et al., 2006) across primates. For gestures, comparisons of whole repertoires have gone further, showing that great apes share much of their gestural repertoire (Byrne et al., 2017). For vocal communication, however, no study has yet compared whole repertoires systematically across great apes.

One obstacle is that repertoires do not share common terms. Each has been described in its own species’ literature, with its own names and units. Calls are named after their sound or after their context of use, and names vary even between research groups studying the same species (Arnaud et al., 2023). Units differ too, as graded calls are split or lumped differently (Grijseels and Malkemper, 2026). Just as comparative anatomy needed comparable structures before evolutionary hypotheses could be tested, comparing vocal evolution across species first requires bringing repertoires into a common frame.

We address this with an approach built on large language model (LLM) agents, which have recently been shown to synthesise scientific literature at expert level (Skarlinski et al., 2024) and to judge texts in close agreement with human raters (Zheng et al., 2023; Gilardi et al., 2023). The agents turn each vocal repertoire into a common format: for every call, a description of its context of use and one of its acoustic form. They then score the similarity of every pair of calls on both dimensions, placing all 80 call types of the four great apes in a shared space of meaning and sound. Descriptions and scores agree with expert judgement, and we release the resulting database as an interactive atlas (https://apecalls.pages.dev).

The comparison reveals a shared core within diverse repertoires. Most calls have a counterpart in another species, and calls used in closely matching contexts sound alike more often than chance. Six call types recur in all four apes: breathy panting in play, screams under attack, hoots that carry to distant group members, harsh, abrupt calls at danger or a rival, and two calls of infants in distress: soft, tonal calls, and very high-pitched ones as distress escalates. Around this core, repertoires also differ, with calls missing in some species and similar sounds put to different uses, and these differences become testable hypotheses about how ecology and social life shape vocal communication. More broadly, the approach opens comparative vocal research to any species with a published repertoire.

## 2 Results

### 2.1 Overview of the approach

We first compiled the vocal repertoires of bonobos, chimpanzees, gorillas and orangutans. Since no repertoire is universally agreed, and experts split and lump calls differently, we took a recent published repertoire for each as reference (Wegdell et al., 2025; Crockford, 2019; Salmi et al., 2013; Hardus et al., 2009a), adding two calls of young bonobos that the adult-only bonobo repertoire omits (de Waal, 1988; Kelly et al., 2017), leading to 80 call types in total (Figure S1). While bonobos (*Pan paniscus*) and chimpanzees (*Pan troglodytes*) are each a single species, gorillas and orangutans each comprise several species, whose repertoires largely overlap; we therefore use one repertoire per group (Section 4.1): Salmi et al. (2013) describe western gorillas (*Gorilla gorilla*), and Hardus et al. (2009a) pool Bornean and Sumatran orangutans (*Pongo pygmaeus* and *P. abelii*). Hereafter, for convenience, we refer to each of the four non-human great apes as a species. Each call then passed through two steps (Figure 1). First, an LLM agent read the literature on the call and wrote two descriptions, one for its context of use and one for its acoustic form, backing every statement with a quoted passage from a cited source (Figure 1b; Section 4.2). Four agents also independently tagged each call with keywords from a small controlled vocabulary of eight contexts and five acoustic contrasts (Table 2), keeping those chosen by at least three. Second, four agents rated the similarity of all 3,160 pairs of calls on each dimension, on a scale from 1 (not at all similar) to 5 (very similar), as one would ask human raters: from the descriptions alone, without call names or species (Figure 1c). Averaging the four ratings gives each pair two scores used throughout: a context similarity and an acoustic similarity.

### 2.2 Why textual descriptions

Our analyses rely on textual descriptions of calls, including their acoustic form, rather than directly on recordings. This choice may seem surprising: why not compare the sounds themselves? Recordings provide access to acoustic detail that descriptions inevitably simplify, and descriptions may reflect researchers’ choices and biases. Yet direct acoustic analyses also require methodological choices, and richer observations do not necessarily yield better representations for a given scientific question. A reliable comparison of call types would require many representative recordings of each type, to distinguish their characteristic properties from variation across individuals, situations, background noise and recording conditions. Language, as often, provides a powerful form of compression, retaining what matters while abstracting away from incidental detail. In practice, where recordings are available, acoustic similarities derived from textual descriptions strongly agree with those computed from recordings with pretrained audio models, reaching about two thirds of the agreement between the models themselves. Agreement is highest where our analyses rely on it: 74% of the call pairs scored 4 or more are among the quarter of pairs closest in the audio embeddings, against 25% by chance (Appendix B).

There are also direct, positive reasons to work with descriptions. Our aim is to compare call types, not individual occurrences, and scientific descriptions are designed precisely to capture the characteristic properties of these types while abstracting away from incidental variation. They embody decades of carefully documented observations and expertise. The same applies to the context of use of calls, which is established through behavioural observations rather than inferred directly from raw videos. Text thus provides a common level of abstraction for both dimensions, readily interpretable by humans, curated by experts, and now amenable to systematic comparison by language models. Our approach builds on this established scientific practice, giving full weight to decades of accumulated expertise and making full use of the resulting knowledge by consolidating descriptions scattered across publications into a unified, auditable, cross-species representation, which can be checked against their sources and, where available, against recordings. Fundamentally, we propose that textual descriptions are not merely convenient substitutes for missing or difficult-to-obtain data: they may constitute the best available synthesis of current knowledge, and an appropriate representation for describing and comparing vocal repertoires. In this work, we test this methodological proposition. Starting from these premises, we provide here the first unified, standardized description of the vocal repertoires of all four non-human great apes.

### 2.3 Agent descriptions, keywords and similarity scores agree with expert judgement

To establish that the approach produces reliable data, we compared its outputs with expert judgement, both for the descriptions and keywords of each call and for the similarity scores of each pair.

#### Descriptions and keywords

For chimpanzees, a species expert had independently written acoustic and context-of-use descriptions for every call. These descriptions played no part in generating the agents’ descriptions and served only as a reference for validation: the same expert compared each agent-written description with them and accepted all 50 descriptions of the 25 call types without revision (Section 4.6). The agents also agreed closely with one another on keywords (Cohen’s *κ* = .85 for contexts and .86 for acoustic contrasts), and the expert accepted every keyword assigned to chimpanzee calls (Section 4.4). Reading the literature alone, the agents thus produced descriptions and keywords that matched expert judgement, supporting their use for the other three species, whose descriptions were not reviewed by an expert.

#### Similarity scores

The four agents rated pairs consistently (mean pairwise Spearman *ρ* = .83 for context and .80 for acoustics), giving their mean an estimated reliability of .95 and .94. The scores also matched an expert who blindly rated 100 pairs (Figure 2; Section 4.6): *ρ* = .85 for context and .78 for acoustics. They also agree on which pairs are highly similar, scored 4 or 5, for 88% of pairs (92% for context, 84% for acoustics). The mean agent score therefore tracks expert judgement, and we use it as the similarity measure throughout.

**Figure 2:**
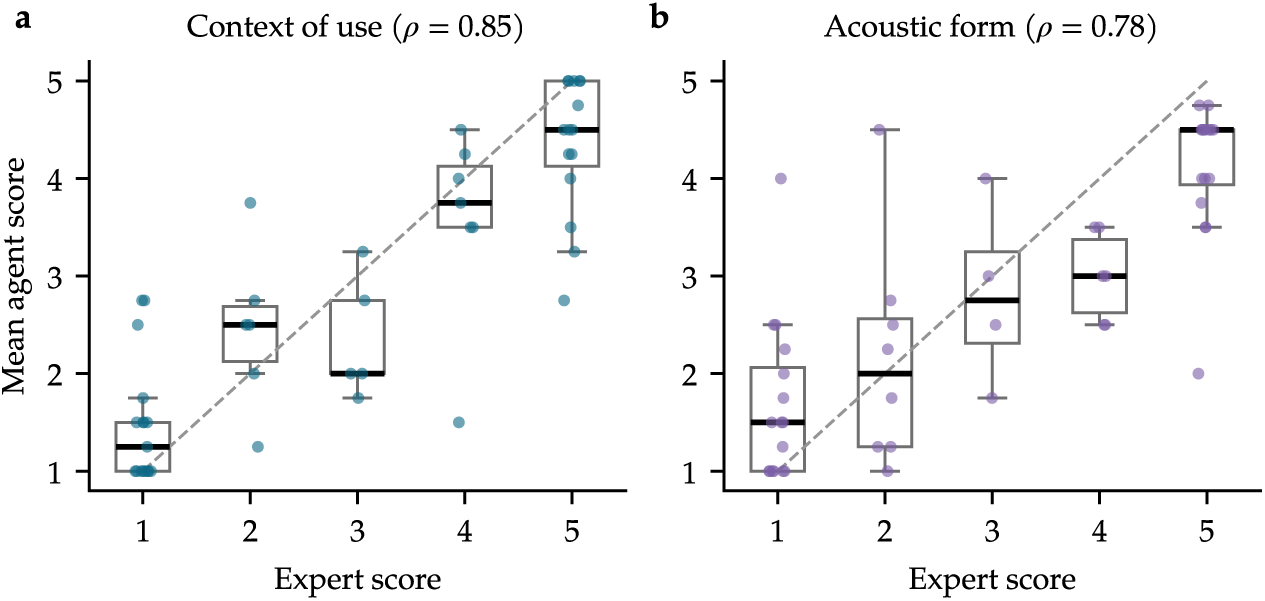
Agent similarity scores track expert judgement. Expert score against mean agent score for each validation pair, for context of use (a) and acoustic form (b); the dashed line marks equal scores. *ρ*: Spearman correlation.

### 2.4 Great ape repertoires share a space of contexts and sounds

With descriptions and scores validated, we turned to what they reveal about the four repertoires. First, we found that most calls have a counterpart in the other species, both in their context of use and in their acoustic form (Figure 3a; all scores in Figure S3). Taking a similarity score above 3 as a match, nearly all calls match at least one call of another species on each dimension, and more than half match a call in every other species, in both context of use and acoustic form (Figure 3a). Some correspondence is expected on both dimensions: all four apes feed, travel, mate, play and face predators and rivals, and they share a vocal apparatus inherited from a common ancestor, so similar contexts and similar sounds recur across their repertoires. Neither kind of overlap, however, implies the other, since a sound shared across species could serve different contexts in each. The more revealing question is therefore whether the two kinds of correspondence coincide: when two calls sound alike, are they also used in similar contexts, and vice versa?

**Figure 3:**
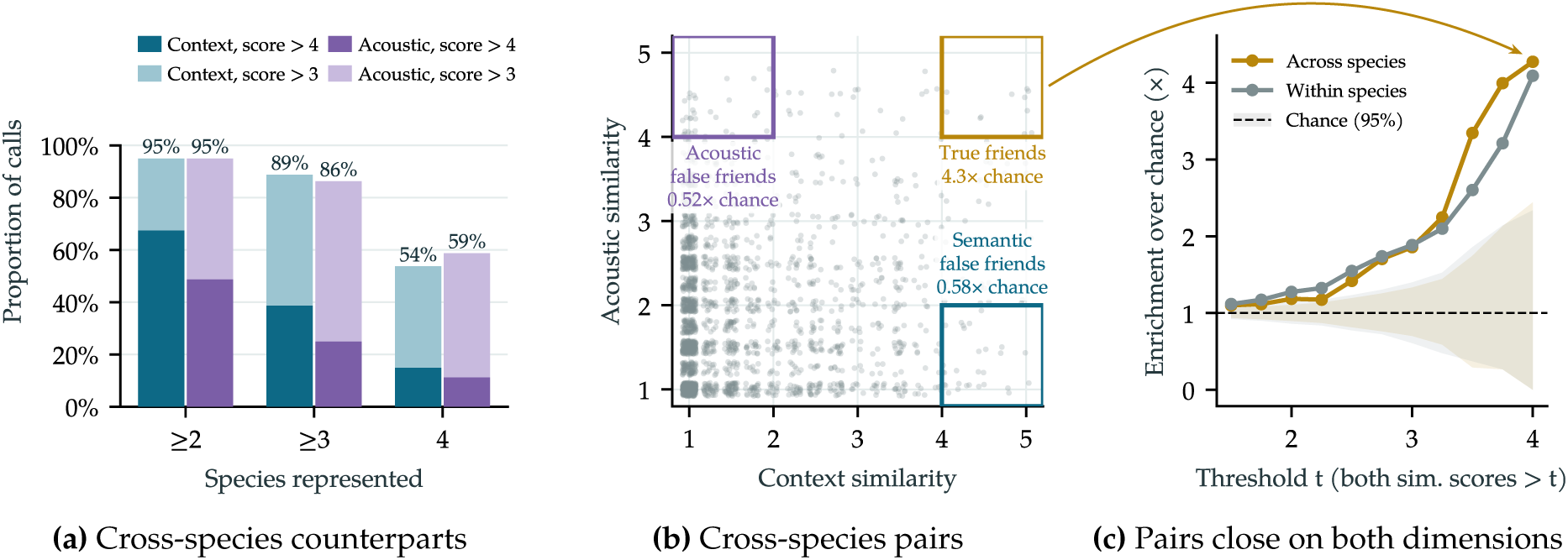
Calls are shared across species, and sound tracks context among the closest pairs. (a) Share of calls with a counterpart in at least two, three or all four species (including their own), for context of use and acoustic form. (b) Every cross-species pair of calls by context and acoustic similarity, with true friends (above 4 on both), acoustic false friends (acoustic above 4, context below 2) and semantic false friends (context above 4, acoustic below 2), each given as observed relative to chance. Each corner is compared with the number of pairs expected in it by chance; because most pairs have low context similarity, far more pairs fall among acoustic false friends by chance than among true friends. (c) The true-friend square of (b) at every similarity threshold *t*: pairs scoring above *t* on both dimensions, relative to chance, within and across species. Intuitively, increasing *t* is equivalent to shrinking the top-right square, which in turn increases the excess over chance.

### 2.5 Calls used in similar contexts sound alike more often than chance

We first asked whether calls used in similar contexts also sound alike. Context and acoustic similarity are positively associated, both within species (*r* = .19) and across species (*r* = .16; Appendix C), and the association is much stronger among the closest pairs. Most pairs of calls differ on both dimensions and say little either way; pairs that match closely on both, which we call *true friends*, however, are more common than chance (Figure 3b), and increasingly so as the match becomes stricter (Figure 3c). Across species, pairs scoring above 3 on both dimensions are 1.9 times more frequent than expected by chance (*p <* .001), and pairs scoring above 4 about 4 times more; pairs above 3 exceed chance within every species and across every species pair (Figure S4).

Within species, the same excess comes mostly from graded variants that repertoires list as separate types, such as the orangutan kiss squeaks given with or without a hand or leaves, and the chimpanzee panted calls. Form and meaning are thus linked throughout the repertoires, and most tightly in the calls that match closely on both, the correspondences we examine in Section 2.6.

To understand what drives this link between form and meaning, we analysed how the acoustic keywords of calls vary with their context keywords (Figure 4). Two links hold after correction for multiple comparisons: food calls are more often soft, and distress calls more often high-pitched, than other calls. Other links are clear in Figure 4 but too weak to reach significance across only 80 calls: calls used in aggression, alarm and distress tend to be loud, aggressive calls low-pitched, food calls single, and coordination calls tonal. These links follow long-standing principles of mammalian vocal communication: threat and alarm calls are loud so that they carry far, soft calls suit a listener close by, and high pitch tends to signal fear and low pitch threat (Morton, 1977; Marler, 1961; Owren and Rendall, 1997; Briefer, 2012; Gustison and Townsend, 2015); calls that keep a group together are among the most individually distinctive (Bouchet et al., 2013), which may favour tonal coordination calls.

**Figure 4:**
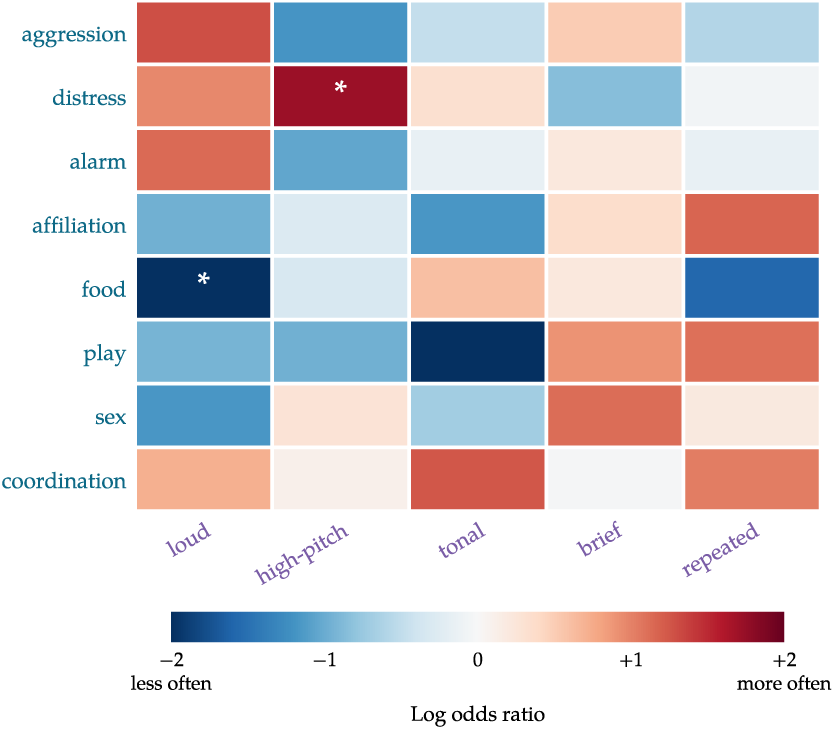
Context of use and acoustic features are linked in consistent ways. Log odds that calls used in a context (rows) have each acoustic feature (columns), compared with all other calls; * significant after correction for multiple comparisons.

### 2.6 A shared core of calls across the non-human great apes

Examining the true friends call by call reveals an alignment between the four repertoires: sets of calls, one per species, that match in both context of use and acoustic form and are recognisable in their spectrograms (Table 1). Together they form a first cross-species dictionary of great ape calls. We assembled its rows from candidates proposed by the similarity scores; on both scores combined, every row ranks in the top 0.3% of all possible rows of one call from each of the same species, far more similar than such random rows (*p <* .005; Section 4.7). The alignment rests on the descriptions alone and is independent of call names, which researchers coined for each species separately and which we report only to identify the calls. Indeed, names would often have hidden a match: the play row pairs bonobo *Pant Laugh*, chimpanzee *Laughter*, gorilla *Chuckle* and orangutan *Ahh Vocalisation*, four names for what is recognisably one call. We warmly encourage readers to listen to the aligned calls on the project website (apecalls.pages.dev/shared-calls), where every recording in Table 1 can be played side by side.

**Table 1:** Six call types correspond across the non-human great apes. Each row groups one call per species that is similar to the others in both context of use and acoustic form; — marks a species with no call that matches on both. Score: mean similarity among the row’s calls, from 1 to 5, for context of use (C) and acoustic form (A); the dark tick marks the mean for two calls from different species. Top: the row’s rank, on both scores combined, among all possible rows of one call from each of the same species; every row is in the top 0.3% and far more similar than such random rows (*p <* .005). Phylogeny: species present in dark grey. ^†^Call with a broader context of use that includes the row’s context. Spectrograms: one representative recording per call, with shared axes within a row, recorded by S. Keenan and F. Levréro (bonobo), M. Leroux (chimpanzee) and R. Salmi (gorilla), and taken from the University of Zurich orangutan call repertoire (Hardus et al., 2009a) (orangutan), except a published recording of the gorilla *Chuckle* (G. Tembrock, Tierstimmenarchiv, Museum für Naturkunde Berlin; CC BY-SA). Call names follow the source repertoires and play no role in the matching. Every recording can be played on the project website: apecalls.pages.dev/shared-calls.

| Context of use | Acoustics | Score | Phylogeny | **Bonobo** | **Chimpanzee** | **Gorilla** | **Orangutan** |
|---|---|---|---|---|---|---|---|
| Social play | Repeated short, breathy, often noisy elements | C 4.9<br>A 3.7<br>Top **0.0007%** | **B** **C** **G** **O** | **Pant Laugh** | **Laughter** | **Chuckle** | **Ahh Vocalisation** |
| Escalated juvenile distress | Very high-pitched calls in repeated bouts | C 4.5<br>A 4.0<br>Top **0.001%** | **B** **C** **G** **O** | **Infant Scream** | **Tantrum Scream** | **Cry** | **Crying And Screaming** |
| Acute distress or attack | Loud, high-pitched, high-intensity calls | C 4.3<br>A 4.0<br>Top **0.002%** | **B** **C** **G** **O** | **Scream**<sup>†</sup> | **Sos Scream** | **Scream**<sup>†</sup> | **Bared-Teeth Scream**<br>no recording |
| Infant or juvenile distress | Soft, tonal calls of rising and falling pitch | C 4.1<br>A 3.3<br>Top **0.02%** | **B** **C** **G** **O** | **Pout Moan** | **Whimper** | **Whimper** | **Soft Hoot / Whimper** |
| Long-distance calling | Loud, far-carrying series of tonal hoots that build in intensity | C 3.3<br>A 3.1<br>Top **0.1%** | **B** **C** **G** **O** | **High Hoot**<sup>†</sup> | **Build Up** | **Hoot Series** | **Long Call** |
| Alarm or threat | Loud, short, harsh calls with abrupt onsets, singly or in short bouts | C 2.9<br>A 3.2<br>Top **0.2%** | **B** **C** **G** **O** | **High Hoot**<sup>†</sup> | **Bark** | **Bark** | **Bark** |
| Food and foraging | Soft, low-pitched, brief noisy calls | C 3.8<br>A 3.3<br>Top **0.3%** | **B** **C** **G** **O** | **Grunt** | **Food Grunt** | **Double Grunt**<sup>†</sup> | — |
| Copulation | High-pitched calls in rhythmic series | C 3.8<br>A 3.3<br>Top **0.3%** | **B** **C** **G** **O** | **Scream**<sup>†</sup> | **Copulation Scream** | — | **Mating Squeals** |
| Copulation (alternative) | Soft, low-frequency, rapidly repeated noisy pulses in long bouts | C 3.2<br>A 3.7<br>Top **0.3%** | **B** **C** **G** **O** | — | **Copulation Pant** | **Copulation Grunt** | **Grumble**<sup>†</sup> |

Six correspondences span all four species, and together they read like a shared core of the great ape vocal repertoire. At play, all four give breathy, panting bursts. Under attack, they scream, loud and high-pitched. To reach others far away, they give series of hoots that build in intensity; and at the sight of danger or a rival, short, harsh calls with abrupt onsets. Their young, too, call alike in distress: softly, with tonal calls, and, as distress escalates, with very high-pitched calls in repeated bouts. Each of these pairings of context and sound has persisted, or arisen again, across some 16 million years of separate evolution, in species that now differ in diet, habitat and social life. Other rows link three species, such as the soft, low-pitched grunts that bonobos, chimpanzees and gorillas give while feeding.

Interestingly, the calls that appear in two rows follow from choices in how repertoires are defined rather than from intrinsic differences in their vocal communication systems. The bonobo repertoire we follow does not separate copulation screams from distress screams (de Waal, 1988), so bonobo *Scream* appears in two rows; and it merges into *High Hoot* calls that earlier repertoires kept apart, such as 1) barks given in alarm and 2) the rhythmic hooting exchanged between distant group members (de Waal, 1988; Keenan et al., 2020), so *High Hoot* appears in both the alarm and the long-distance rows (Wegdell et al., 2025). The gaps that remain are more meaningful. Copulation calls show a curious symmetry. The apes use two very different calls, rhythmic, high-pitched series and soft, low-pitched, pulsed calls, and each is shared by three species: chimpanzees and orangutans give both, while the bonobo repertoire lists only the first and gorillas give only the second (de Waal, 1988; Bermejo and Omedes, 1999; Salmi et al., 2013). Orangutans, unlike the other great apes, have no food calls at all (Hardus et al., 2009a; Lameira et al., 2022), possibly because they forage largely alone.

### 2.7 Shared sounds, different uses

Sounding alike, however, does not always mean being used alike. Calls that sound alike across species but are used in different contexts, which we call *acoustic false friends* (above 4 for acoustic form, below 2 for context of use), occur only about half as often as expected by chance (0.52 times; *p <* .001), as the link between form and meaning predicts, but they are excellent examples of how a shared sound can be put to different uses.

The clearest case is the grunt, a shared name that hides different uses. All four apes give soft, brief, low-pitched, noisy grunts, but bonobos, chimpanzees and gorillas give them while feeding, resting or setting off to travel, and orangutans during play and courtship. Simple forms like these seem to belong to a common acoustic toolkit, which species can use differently.

The reverse, *semantic false friends*, are calls used in the same context that sound different (above 4 for context of use, below 2 for acoustic form). They are just as rare (0.58 times; *p <* .001; Figure 3b). Most arise where the apes use two kinds of call for the same situation, such as soft, tonal calls and loud screams in infant distress, or high-pitched and low, pulsed calls during copulation. The rest are single pairs in which one species meets a shared situation with a different sound, as orangutans do at danger with the kiss squeak, a voiceless sound sucked through pursed lips and often lowered in pitch with a hand or leaves (Hardus et al., 2009b).

## 3 Discussion

### 3.1 A shared core within diverse repertoires

Great apes have diverged for some 16 million years in diet, habitat and social life, yet we find that their vocal repertoires still share a common core. Most calls have a counterpart in another species, calls that closely match in context of use tend to match in acoustic form too, and six call types recur in all four species: breathy, panting calls in play; loud, high-pitched screams under attack; hoots that build in intensity to reach distant group members; harsh, abrupt calls at danger; and two calls of infants in distress: soft, tonal calls, and very high-pitched ones as distress escalates. Together these calls form a shared vocal core that has persisted, or re-emerged, through their separate evolution. This core extends, to all four great apes and with quantitative support, the correspondence that Marler and Tenaza (1977) observed between chimpanzee and gorilla calls.

The calls of this core have one thing in common: each belongs to a situation that every ape, and indeed most mammals, regularly face. In each, the sound suits the situation, as long-standing accounts of vocal communication predict (Morton, 1977; Owren and Rendall, 1997; Briefer, 2012): alarm and long-distance calls are loud, because they must carry far; screams under attack are high-pitched, as calls made in fear tend to be across mammals; calls at danger or a rival are harsh, with abrupt onsets that listeners find hard to ignore; and infants in distress call softly to a mother nearby, and louder and higher as distress grows (Levréro and Mathevon, 2013; Kelly et al., 2017; Thévenet et al., 2023). Common ancestry and convergence reinforce each other in explaining this: descent supplied a common vocal apparatus and a common starting repertoire, and shared constraints have held calls close to it ever since.

Great ape repertoires also differ in revealing ways. The differences that remain look biological: gorillas lack the high-pitched copulation call, and orangutans, which forage largely alone, have no food calls. Shared sounds, too, have been put to different uses, as with soft, low-pitched grunts, which bonobos and chimpanzees give while feeding or resting but orangutans in play and courtship. Such differences offer a way to work backwards from present-day repertoires to the pressures that shaped them: a call missing in a species that forages alone, or a sound put to new use in another, each becomes a testable hypothesis about how ecology and social life remodel vocal communication (Morton, 1975; Endler, 1992; Charlton et al., 2019).

### 3.2 A scalable approach to comparing vocal repertoires

Beyond these findings, this study provides, to the best of our knowledge, the first unified comparative database of vocal call types across non-human great apes. It also provides a reproducible and scalable framework for building such databases: LLM agents distil decades of field research into evidence-backed descriptions of each call’s context of use and acoustic form, and score the similarity of every pair of calls as an expert would, in close agreement with expert judgement (Section 2.3). Because the framework draws only on the published literature, it can extend to any species with a published repertoire, and the great ape database is its first, concrete instance. We release the database as an interactive atlas (https://apecalls.pages.dev), in which every description, source and score can be inspected and revised as knowledge of each species grows.

Comparing calls by how their context of use and acoustic form are described, rather than by their names, also avoids a common pitfall of cross-species comparison. Call names were coined species by species, some after a call’s sound (grunt, hoot) and others after its use (copulation call), and they vary even between research groups studying the same species (Arnaud et al., 2023). Across species, they are therefore somewhat arbitrary and often misleading. Compared by their descriptions, calls that names keep apart come together, as the four play calls named *Pant Laugh*, *Laughter*, *Chuckle* and *Ahh Vocalisation* do, and calls that a shared name brings together come apart, as the three calls named *Grunt* do. Because its rows do not depend on names, the correspondence table also offers a translation between repertoires: a common reference for relating each species’ call types to those of others, and a starting point for harmonising call names across repertoires.

### 3.3 Limits and extensions

Our comparison of the acoustics of calls is based on textual descriptions rather than on audio recordings of the calls themselves. On the one hand, descriptions compress fine acoustic structure, such as frequency modulation, the timing of units, and nonlinear phenomena. On the other hand, they have several advantages for a scalable comparison across species. First, recordings are seldom available: of 220 studies describing the vocal repertoires of 197 mammal species, fewer than 2% released the underlying raw audio (Grijseels and Malkemper, 2026). Second, descriptions capture which features experts consider salient, are unaffected by background noise and uneven recording conditions, and put acoustic and contextual information into the same format, so that both can be scored with the same tools and compared directly.

Our comparison is also only as good as its sources. Published repertoires define call types with different methods (Grijseels and Malkemper, 2026), split or merge graded variants differently, and rest on uneven research effort across species, with some call types studied in depth and others described from few observations. Apparent differences between repertoires may therefore reflect how they were built as well as how the apes communicate. The framework can turn this problem into a question: run on alternative repertoires of the same species, it can show which classification aligns most coherently with those of related species.

Because it needs only a published repertoire, the approach can extend to the many species whose vocal repertoires have already been described. A broader comparison would first let us ask what makes great apes distinctive: whether their calls resemble one another more closely than those of more distant species, and which calls or contexts are present in other lineages but missing in great apes, or the reverse. More broadly, it could then test whether correspondences between form and meaning are concentrated within clades, recur in distant species facing similar communicative problems, or vary with ecology and social organisation. And because shared acoustic features may let one species make sense of another’s calls (Magrath et al., 2015; Schlenker et al., 2026), the correspondences identified here are natural candidates for studies of interspecies comprehension.

Great ape vocal repertoires, long studied one species at a time, can now be read side by side. Doing so reveals a shared core of calls that has persisted, or re-emerged, through millions of years of separate evolution, set within repertoires that each lineage has reshaped in its own way. The database and framework introduced here make this comparison open, revisable and extensible: a first step towards a comparative map of vocal communication across species.

## 4 Methods

### 4.1 Repertoires

We compared the vocal repertoires of the four non-human great apes: bonobos, chimpanzees, gorillas and orangutans. No repertoire is universally agreed for any of them, since researchers split and lump graded calls differently (Appendix A.1), so we anchored each in a recent published repertoire: Wegdell et al. (2025) for bonobos, Crockford (2019) for chimpanzees (using its call variants rather than its broader call types), Salmi et al. (2013) for gorillas and Hardus et al. (2009a) for orangutans. Bonobos (*Pan paniscus*) and chimpanzees (*Pan troglodytes*) are each a single species, whereas gorillas and orangutans each comprise several; we used one repertoire per group, because their repertoires largely overlap and a full repertoire is not available for every species. For gorillas, Salmi et al. (2013) describe western gorillas (*Gorilla gorilla*); their 17 call types include all 16 described for mountain gorillas (*G. beringei beringei*), the best-studied eastern gorillas, plus one more, with only a few used in different contexts. For orangutans, Hardus et al. (2009a) pool Bornean and Sumatran orangutans (*Pongo pygmaeus* and *P. abelii*) across field sites on both islands, where seven call types vary in presence between sites; no repertoire has yet been published for Tapanuli orangutans (*P. tapanuliensis*), described as a species only in 2017 (Nater et al., 2017). Comparing great apes at this level is common practice (e.g. Davila Ross et al., 2009), and for convenience we refer to each of the four as a species. From these source repertoires, we retained vocal call types and excluded non-vocal items (chimpanzee *lip smack*, *tooth clack* and *raspberry*; orangutan *chomps*, *grinding*, *nest smacks* and *raspberry*), as well as orangutan calls described as captive-only or outside the wild repertoire (*Donald Duck*, *faux-speech*, *home call*, *voiced blow*, *whine*, *whistle*, *frustration whine*, *squeak* and *wookie*). Because the bonobo repertoire covers adults only (Wegdell et al., 2025), we added the two calls of infants and juveniles that it leaves out, the pout moan (de Waal, 1988; Bermejo and Omedes, 1999; Keenan, 2017) and the infant scream, or tantrum (Kelly et al., 2017; Thévenet et al., 2023; Oller et al., 2019), both confirmed and recorded by a bonobo expert among the authors (FL). The retained repertoires comprise 13 call types for bonobos, 25 for chimpanzees, 17 for gorillas, and 25 for orangutans (Tables S1 to S4).

### 4.2 Large language model agents

We used large language model (LLM) agents to write the descriptions, assign the keywords and score similarities. These are language models that can read source documents, search the literature and draw on their own knowledge. Descriptions were written by Claude Code (Claude Opus 5.5). Keywords and similarity scores were each produced by four independent runs, two of Claude Code (Claude Sonnet 5.5) and two of Codex (GPT-6.1 Sol), each in a separate session without access to the other runs. Small open language models scoring the same pairs reproduce the main results (Appendix D). The instructions given to the agents are reproduced in Appendix E.

### 4.3 Description generation

For each retained call, an agent wrote a context-of-use description and an acoustic description from the published literature, following a written style guide (Figure S5). Both describe properties rather than call names (e.g., “soft, low-pitched, noisy units” rather than “grunts”), each is limited to its own dimension, and each follows the call category as its source repertoire defines it. The agent started from the repertoire papers and a core set of supporting studies selected by the authors (de Waal, 1988; Bermejo and Omedes, 1999; Clay and Zuberbühler, 2009; Schamberg et al., 2017, 2023; Slocombe, 2005; Slocombe and Zuberbühler, 2010; Fossey, 1972; Spillmann et al., 2010), and searched for further primary sources where these were incomplete, adding 38 sources (Bouchard and Zuberbühler, 2022; Clay et al., 2015, 2016; Crockford and Boesch, 2003; Crockford et al., 2015, 2018; Davila Ross et al., 2009; de Boer et al., 2015; Fedurek, 2013; Fedurek et al., 2016; Genty et al., 2014; Gruber and Zuberbühler, 2013; Hardus et al., 2009b; Hedwig et al., 2014; Keenan, 2017; Keenan et al., 2020; Kelly et al., 2017; Lameira et al., 2013; Lameira and Hardus, 2023; Lameira et al., 2024; Laporte and Zuberbühler, 2011; Levréro et al., 2019; Luef et al., 2016; Nishida et al., 1999; Oller et al., 2019; Perlman and Salmi, 2017; Salmi and Doran-Sheehy, 2014; Salmi et al., 2014; Schamberg et al., 2016; Schel et al., 2013; Seyfarth et al., 1994; Slocombe and Zuberbühler, 2007; Slocombe et al., 2009; Thévenet et al., 2023; Townsend et al., 2008; van Schaik et al., 2013; Wich et al., 2012; Zuberbühler, 2000). Every statement had to be supported by a quoted passage, with page, from a cited source; the quotes are recorded with each description.

### 4.4 Keyword annotation

To summarise the descriptions in comparable terms, we defined a small controlled vocabulary of eight contexts of use and five acoustic contrasts (Table 2), and four agents annotated every call independently, following the instructions in Figure S7. Context keywords mark each principal use of the call and are read from the context description only; each acoustic contrast takes one value, or none if the acoustic description does not specify it. We kept each keyword chosen by at least three of the four agents.

**Table 2:**
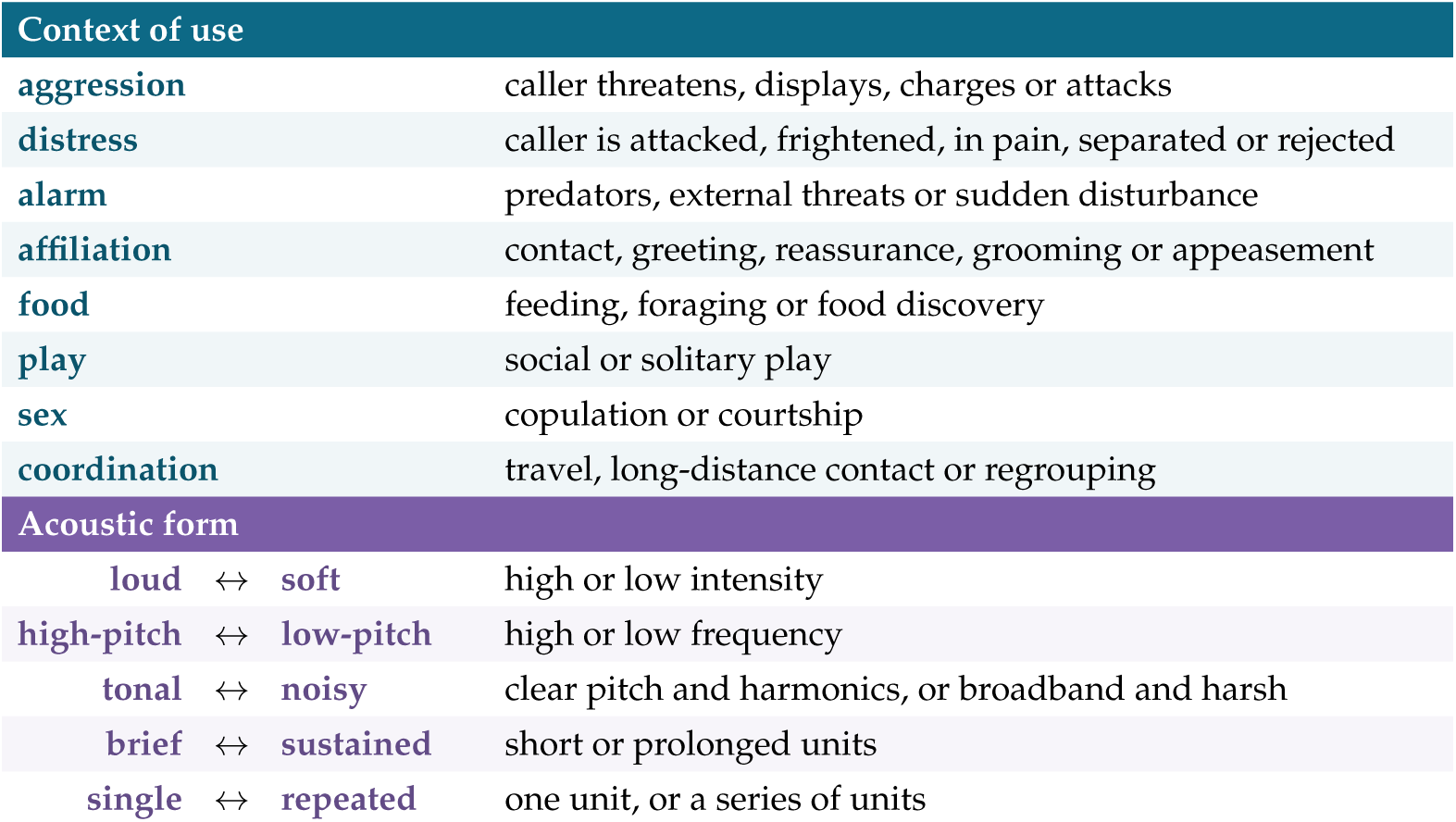
Keywords used to annotate calls. Context keywords mark each principal use of a call; acoustic keywords take one value per contrast, or none if the description does not specify it.

| **Context of use** |  |
|---|---|
| **aggression** | caller threatens, displays, charges or attacks |
| **distress** | caller is attacked, frightened, in pain, separated or rejected |
| **alarm** | predators, external threats or sudden disturbance |
| **affiliation** | contact, greeting, reassurance, grooming or appeasement |
| **food** | feeding, foraging or food discovery |
| **play** | social or solitary play |
| **sex** | copulation or courtship |
| **coordination** | travel, long-distance contact or regrouping |
| **Acoustic form** |  |
| **loud** ↔ **soft** | high or low intensity |
| **high-pitch** ↔ **low-pitch** | high or low frequency |
| **tonal** ↔ **noisy** | clear pitch and harmonics, or broadband and harsh |
| **brief** ↔ **sustained** | short or prolonged units |
| **single** ↔ **repeated** | one unit, or a series of units |

### 4.5 Similarity scoring

Similarity between two meanings, or two sounds, is intrinsically difficult to quantify. We compared calls through their descriptions rather than their recordings: descriptions sit at a level of abstraction suited to cross-species comparison, retaining the features that experts consider diagnostic while abstracting away from background noise and recording conditions. To score them, we followed the LLM-as-a-judge approach (Zheng et al., 2023; Gilardi et al., 2023), asking agents to rate pairs of descriptions as one would ask human raters. Each agent scored all 3,160 pairs among the 80 calls from their numbered descriptions, for one dimension at a time, context of use or acoustic form, without call names or species, on a 1–5 scale anchored only at its endpoints (1, not at all similar; 5, very similar), following the instructions in Figure S6. Each agent was asked to compare the two descriptions of every pair itself rather than rely on shortcuts, and could divide the pairs among subagents. Four agents scored each dimension independently, and the similarity of a pair is the mean of the four scores. This yielded one context and one acoustic similarity matrix over all 80 calls (Figure S3), which support all subsequent analyses.

### 4.6 Expert validation

#### Descriptions and keywords

A chimpanzee expert (ML) independently wrote a context-of-use and an acoustic description for every chimpanzee call, which we used to validate those generated by the agents. A separate agent identified discrepancies between the generated and expert descriptions, ranked entries from greatest to least discrepancy, and cited supporting passages from the source literature for each flagged difference. The same expert reviewed the comparisons in that order, assessing the cited evidence alongside their own knowledge, rated each context-of-use and acoustic description as Accept, Minor revision, Major revision or Replace (Table S7), and wrote a corrected version of every description they did not accept. They also reviewed the keywords of all chimpanzee calls against their descriptions. We measured agreement among the four keyword agents as the mean pairwise Cohen’s *κ*.

#### Similarity scores

We measured agreement among the four agents as the mean pairwise Spearman correlation over all 3,160 pairs, and the reliability of their mean with the Spearman–Brown formula. The chimpanzee expert (ML) scored 50 pairs per dimension (40 across species and 10 within species), sampled across the range of mean agent scores, from the same descriptions and instructions and without seeing the agents’ scores. We compared expert and mean agent scores with the Spearman correlation, and with the share of pairs that both place among the highly similar (expert score of 4 or 5; mean agent score of 3.5 or more, which rounds to 4 or 5) or both place below.

### 4.7 Analyses and statistics

#### Coverage

For each call and each dimension, we counted the species with at least one call scoring above 3 (or above 4) with it, including the call’s own species.

#### Form and meaning

We measured the association between context and acoustic similarity as the Pearson correlation of the two scores over call pairs, within species and across species. To test whether the association is concentrated in true friends, we measured the enrichment of call pairs scoring above a threshold *t* on both dimensions, for *t* from 1.5 to 4 in steps of 0.25: the observed count relative to its expectation under the permutation null.

#### Keyword associations

Each acoustic contrast was coded as one value (+1), the other (−1) or unstated (0), and its association with each context was estimated by ordinal logistic regression, comparing calls used in that context with all other calls, with likelihood-ratio tests, corrected for the 40 tests by false discovery rate (Benjamini and Hochberg, 1995).

#### Correspondence table

The rows were selected by consensus among the authors, starting from candidates proposed by the similarity scores: groups of calls from different species that score high with one another on both dimensions. We kept a row when, on reading their descriptions, its calls shared both context of use and acoustic form, and the rows were reviewed by the experts on chimpanzees, bonobos and gorillas among the authors (ML, FL, RS). For each row and dimension, and for both combined (the sum of the two scores), we compared the mean score among the row’s calls with 10,000 random rows, each replacing every call with a randomly chosen call of the same species (one-sided).

#### False friends

We counted cross-species pairs scoring above 4 for acoustic form and below 2 for context of use (acoustic false friends), and pairs scoring above 4 for context of use and below 2 for acoustic form (semantic false friends), and report each number relative to its expectation under the permutation null.

#### Permutation tests

Pairs that share a call are not independent, so all comparisons with chance shuffle call labels within each species, keeping each call’s scores together, except the row test of the correspondence table, which draws random calls; every test uses 10,000 permutations or draws. Tests are two-sided for correlations (Mantel tests) and one-sided for the enrichment of true friends, the deficits of acoustic and semantic false friends and the correspondence rows. *p*-values are (1 + *k*)/(1 + *n*), where *k* counts the *n* permutations at least as extreme as the observed value.

### 4.8 Data availability

The call descriptions, the agents’ similarity scores for every pair of calls, the context and acoustic keywords, the expert’s blind ratings and the audio-model embeddings of the recordings are available at https://github.com/emalgorithm/ape-calls (MIT licence). They can also be browsed at https://apecalls.pages.dev, together with the sources and quoted passages behind each description and recordings of the calls. The 239 clips of 41 bonobo, chimpanzee and gorilla calls used in the audio check (Appendix B), cut from 228 recordings, are available at https://huggingface.co/datasets/apecalls/recordings (CC BY 4.0). They were recorded by S. Keenan and F. Levréro (bonobos, captive in three zoos), M. Leroux (chimpanzees) and R. Salmi (gorillas). The orangutan recordings in Table 1 and on the website come from the University of Zurich orangutan call repertoire (Hardus et al., 2009a) and are used with the authors’ permission. The recording of the gorilla *Chuckle* comes from the Tierstimmenarchiv, Museum für Naturkunde Berlin (CC BY-SA).

### 4.9 Code availability

The code that reproduces every number and figure of this paper from the data above is available at https://github.com/emalgorithm/ape-calls (MIT licence). A single command reruns the whole analysis in about a minute; random procedures use fixed seeds, so every run gives the same results.

## Acknowledgements

We thank Daniela Hedwig, Tara Stoinski and Veronica Vecellio for sharing their field observations of gorilla copulation, and Adriano Lameira for helpful discussions. We acknowledge ISCRA for awarding this project access to the LEONARDO supercomputer, owned by the EuroHPC Joint Undertaking and hosted by CINECA (Italy).

## Funding

This work was supported by the MUR FIS2 grant n. FIS-2023-00942 “NEXUS” (CUP B53C25001030001).

## Competing interests

The authors declare no competing interests.

## A Call repertoires

**Figure S1:**
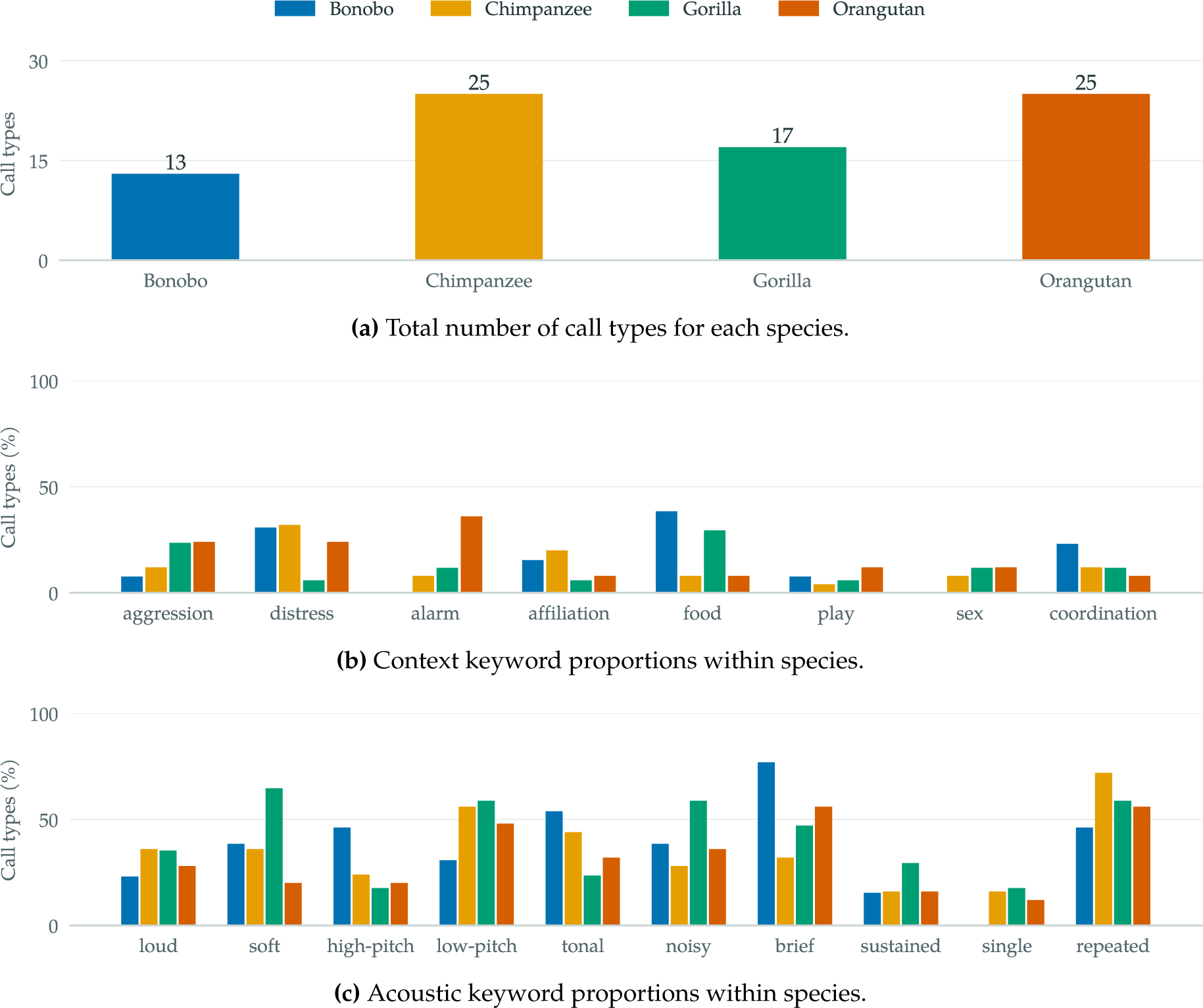
The four repertoires differ in size but not in their mix of contexts or acoustic features. (a) Number of call types per species. (b, c) Share of each species’ calls tagged with each context (b) and acoustic (c) keyword; keywords are not exclusive, so shares do not sum to 100%. Neither context (*χ*^2^(21) = 26.9, *p* = .17) nor acoustic shares (*χ*^2^(27) = 20.7, *p* = .80) differ between species.

**Table S1:** Bonobo vocal repertoire (13 call types).

| **Call** | **Context of use** | **Acoustic form** |
|---|---|---|
| **Contest Hoot** | Directed by males at a particular individual in agonistic challenges, often before a chase; also during play. | Series of brief, tonal, low-noise units with a shallow arched pitch contour peaking near 2.3 kHz, at one or two per second. |
| **Grunt** | Given during calm feeding and close-range foraging, especially on less-preferred foods. | Soft, very brief, low-pitched, breathy noisy sounds, mostly unvoiced with formant bands, given singly or in irregular series. |
| **High Hoot** | Exchanged between out-of-sight parties during feeding, rest and travel, often before party movement; also in group excitement, alarm at disturbances, agonistic chases and on finding food trees. | Loud, far-carrying, high-pitched tonal units (about 0.25 s) with an arched contour peaking near 2.3 kHz, in rhythmic bouts; variants include isolated rise-fall units, units with a noisy or rasping part, and shorter, medium-intensity units. |
| **Infant Scream** | Given by dependent infants and young juveniles in distress: when harassed by a sibling or caught up in aggressive interactions, and when begging the mother for help or to be picked up. | Shrill, very high-pitched calls (mean pitch about 2.7 kHz, peaks near 3.8 kHz) in one or more bursts of about 0.5 s, only partly voiced, with low harmonicity and marked nonlinear, dysphonated sections. |
| **Low Hoot** | Given before or during travel and when separated parties reunite; also during group excitement. | Rapid rhythmic series of short, very low-pitched, noisy units voiced on both inhalation and exhalation, about three or four per second. |
| **Pant Grunt** | Directed by lower-ranking to higher-ranking individuals, mostly males, on approach, before expected aggression or at reconciliation. | Rhythmic series of very brief, breathy, partly noisy exhalations with abrupt onset and rising pitch, one or two per second; inhalations silent. |
| **Pant Laugh** | Given during social play such as wrestling, chasing and tickling, mostly by the subordinate partner. | Usually soft, low-pitched, noisy panting in irregular accelerating and decelerating series, produced on exhalation or alternating exhalation and inhalation. |
| **Peep** | Given mostly during feeding, especially on preferred foods, and in calm exchanges among nearby individuals. | Very brief (about 0.1 s), soft, high-pitched, closed-mouth pure tonal calls with a flat or slightly modulated contour and few harmonics. |
| **Peep Yelp** | Given during feeding and in calm exchanges among nearby individuals; also by subordinates facing aggression. | Soft, brief (about 0.15 s), moderately high-pitched pure tonal calls with few harmonics and a variable, usually rising or arched contour. |
| **Pout Moan** | Given mainly by infants and juveniles when begging: early in life as a request for the nipple or a complaint about the mother’s behaviour, later when begging for food, objects or body contact, often after refusal; also by adolescent males as appeasement toward a dominant male that treats them roughly. | Soft, low-pitched, melodious, whining tonal units under 0.2 s, with two harmonics below 1.5 kHz and a rising or single-peaked contour, given singly or in pairs, occasionally in long rhythmic series. |
| **Scream** | Given by victims of aggression and in other stressful situations; also by females during copulation. | Very loud, shrill, long (about 0.5 s) high-pitched calls rich in harmonics, often rasping with noisy nonlinear sections, usually repeated in series. |
| **Whistle** | Opens calling bouts during feeding, rest and travel, often before approaching another party; also during displays, and in variant forms during grooming, agonistic chases and females’ copulation calling. | Long (up to 1.5 s), loud, high-pitched pure tonal calls with a sustained flat or wavering contour, singly or in twos or threes; variants include long low-pitched ones and ones with a rasping, harmonic-rich middle. |
| **Yelp** | Given during feeding and foraging, proportionally more with medium- or low-preference foods. | Very brief, tonal, low-noise calls with a steep, rapidly falling pitch contour, given singly or in short series of up to three. |

**Table S2:** Chimpanzee vocal repertoire (25 call types).

| **Call** | **Context of use** | **Acoustic form** |
|---|---|---|
| **Alarm Bark** | Given on encountering dangerous animals such as snakes, leopards or buffalo, and at dead or dying group members; also at unfamiliar, disturbing objects. | Loud, long (over about 170 ms), pure-toned call of middle pitch with an early pitch peak; repeated in longer series than in other contexts. |
| **Alert Hoo** | Given on discovering concealed threats, especially camouflaged venomous snakes or wire snares; also at puzzling or unusual events such as earth tremors. | Quiet, low-pitched (under 500 Hz), short tonal units with little frequency modulation, usually in series at slow rates; peak pitch often higher than resting or travel variants. |
| **Bark** | During social excitement and agonistic encounters, notably by onlookers of fights or displays; also as threats toward distant opponents or other species. | Loud, sharp calls with abrupt onset, often noisy and generally low-pitched, with a rise-fall frequency contour; shorter and lower than high-pitched distress calls; single or in short series. |
| **Build Up** | Within long-distance calling sequences given during displays, travel, arrival at food sources, feeding and rest; prolonged when companions join in chorus. | Rhythmic series of short, low-frequency tonal units sounded on both inhalation and exhalation, growing louder and grading into a loud, high-pitched culmination. |
| **Climax Scream** | At the peak of long-distance calling sequences given while travelling, resting or feeding in food trees, often recruiting others and when calling in chorus. | One to several very loud, high-pitched units in quick succession, with the highest fundamental frequency in the repertoire; far-carrying, and preceded by a rapid panted series. |
| **Copulation Pant** | Given by males during copulation, which occurs mainly with females at maximal sexual swelling. | Rapid, regular rhythmic breathing sounds, usually unvoiced, soft and low-frequency, though louder than the same breathing pattern in greeting or grooming. |
| **Copulation Scream** | Given by females during copulation, beginning after mounting and intromission and continuing into its final stage. | Rhythmic series of short, high-pitched tonal units with clear harmonics (fundamental about 700-1000 Hz), given in fast succession; audible to about 50 m. |
| **Cough** | Given by a dominant, annoyed individual to a subordinate as a mild threat, e.g. a mother toward a playmate wrestling too roughly with her offspring. | Short, single, low-frequency noisy sound uttered through a slightly open mouth, without harmonic structure; a one-syllable unit. |
| **Food Grunt** | Given when approaching, collecting or eating food, especially on arrival at a food patch and during the first seconds to minutes of feeding. | Soft, low-pitched, noisy and weakly tonal units in long bouts of many calls with irregular timing, not panted; grades into higher-pitched, tonal variants. |
| **Greeting Grunt** | Given by subordinates to higher-ranking individuals when approaching or greeting them, or as submission to an approaching aggressive individual. | Series of noisy, low-frequency units panted in a rapid rhythm, sounded on both inhalation and exhalation; soft to loud, grading into sharper, louder panted calls. |
| **Grunt** | Given during rest and nest building, and in short exchanges between affiliated individuals as they start travelling or resting or hear another approaching. | Soft, short, low-frequency units given singly or in short bouts of few calls. |
| **Hunt Bark** | Given while hunting monkeys, chiefly red colobus, or while watching others hunt. | Short exhaled call (under about 170 ms) with a rise-fall frequency contour, usually single rather than linked by audible inhalations, and followed by further calling. |
| **Infant Hoo** | By infants seeking the mother, e.g. when unable to reach the nipple, after separation or when begging food; also by mothers recalling a lagging infant. | A single soft, tonal, low-frequency unit, sometimes uttered several times in succession rather than as a continuous rising and falling series. |
| **Laughter** | During social play, especially physical-contact play such as wrestling, tickling and play-biting; given mostly by infants and juveniles. | Hoarse, noisy, low-frequency units in irregular rhythm, produced on alternating exhalations and inhalations, with voicing mainly on the inhalation and irregular vocal-fold vibration. |
| **Nest Grunt** | Given when looking for a nest site, while building a nest, or when settling down for the night. | A distinctive doubled call made of two units, given around nest building. |
| **Pant** | During greetings, often with the open mouth pressed against the partner, during grooming, and in intense excitement such as arrival at a rich food source. | Soft, usually unvoiced, low-frequency breathing sounds in a rapid, regular rhythm, with audible inhalations as well as exhalations. |
| **Panted Bark** | Given by subordinates in tense greetings, when meeting or about to join dominant individuals. | Series of loud, sharp exhaled units with abrupt onsets, joined by voiced inhalations; intermediate in a graded series between low, noisy panted units and frenzied high-intensity ones. |
| **Panted Scream** | Given by highly fearful subordinates, typically in submissive greeting after an aggressive gesture from a dominant. | Frenzied, rapid series of loud, high-pitched units separated by audible panted breaths; the most intense extreme of the graded series of panted submissive calls. |
| **Rest Hoo** | Given while resting or otherwise stationary, including feeding, often toward the end of a resting bout and mainly when close companions are nearby. | Quiet, tonal, low-pitched single unit (peak about 220 Hz), longer (about 0.3 s) and more frequency-modulated than travel variants; almost never repeated in series. |
| **Roar** | During charging displays by highly aroused individuals, and in aggression within the group and toward neighbouring communities. | Continuous, low-pitched loud calling that replaces the high-pitched peak units at the culmination of long-distance calling sequences. |
| **Scream** | During agonistic interactions, mainly by victims and less often by aggressors; also during intense social excitement or feeding. | Loud, high-pitched, arched tonal units with variable harmonics and noise, almost always in bouts of seconds to minutes and mainly exhaled; contour ending differs between victims and aggressors. |
| **Sos Scream** | Given by victims during or after being physically attacked or chased by a group member; also on detecting a leopard. | Loud, conspicuous high-pitched tonal units with harmonics in long, slow series; units longer (about 0.4-0.6 s), higher (mean pitch about 650-700 Hz) and later-peaking than under mild threat. |
| **Tantrum Scream** | Given by infants and juveniles in temper tantrums when the mother refuses carrying, nursing or food sharing; social frustration without physical threat. | Loud, high-pitched tonal units in prolonged bouts, very similar to severe-attack calls; intense bouts voiced on both high-energy exhalations and low-energy inhalations, sometimes breaking into hoarse rasping. |
| **Travel Hoo** | Given just before or at departure by individuals initiating travel or recruiting companions, especially when allies are present; also during travel. | Quiet, low-pitched (100-200 Hz), short (0.1-0.2 s), barely modulated voiced units, usually two or three per bout with stepwise falling pitch and short intervals. |
| **Whimper** | Given by distressed infants and juveniles separated from the mother or refused carrying or feeding; also by frustrated adults begging or in competitive feeding. | Series of soft, low-frequency tonal units with variable harmonics, whose pitch and loudness rise and fall across the bout and may build into loud high-pitched calling. |

**Table S3:** Gorilla vocal repertoire (17 call types).

| **Call** | **Context of use** | **Acoustic form** |
|---|---|---|
| **Bark** | Mostly by the adult male when mildly alarmed, e.g. on sudden contact with humans or unexpected nearby noises; also when initiating group movement. | Loud, abrupt, harsh, mostly noisy low-frequency sound with energy below about 3 kHz; units 0.2-0.4 s, usually two-syllabled, given singly or repeated a few times; softer three-note variants have a higher middle note. |
| **Chuckle** | During social play involving physical contact, such as wrestling, tickling and chasing, mainly by infants and juveniles; not heard from animals playing alone. | Soft, raspy, noisy exhaled sounds without regular voicing, in irregularly spaced short units (0.02-0.10 s); exhalations sometimes alternate with inhaled sounds. |
| **Copulation Grunt** | During copulation, mainly by the mating adult male but also by the female, continuing throughout the mating act. | Soft, low-pitched, guttural, mostly noisy staccato pulses repeated rapidly (about 9 per second) in long sequences of more than 80 units. |
| **Cough Grunt** | During within-group aggression, by an individual threatening or displacing another, e.g. in disputes over feeding positions, or by a bystander directing it at quarrelling group members. | Soft, abrupt, low-frequency, mostly noisy units of about 0.2 s, usually in series of several at 0.15-0.4 s intervals that tend to grow louder and faster; includes rapid, whispered, forcefully exhaled variants. |
| **Cry** | By infants when the mother refuses nipple contact; also when left behind or separated from the mother, or stranded and needing help. | Loud, high-pitched (median energy about 2.6 kHz) sounds mixing tonal and noisy energy, repeated in long bouts; prolonged bouts can escalate into noisier, less structured sounds. |
| **Double Grunt** | Mostly during foraging, less often resting and travel; frequently exchanged between group members, given especially often by the adult male. | Soft, low-pitched, two-part unit (about 0.7-0.8 s in total), mostly noisy but sometimes partly tonal, the second part often falling; given once or repeated. |
| **Grumble** | During travel, travel pauses, resting and foraging in roughly equal measure, by all age-sex classes. | Soft, prolonged (about 1.5-2 s, up to 5 s), very low-pitched sound (mean fundamental about 30 Hz) with variable tonal and noisy content; given alone or after short units. |
| **Hoot Chestbeats** | By the adult male during displays toward other groups or lone males, and during displays within his own group. | Loud series of about 10-15 short (about 0.15 s), largely tonal units at intervals of a second or less, starting low and becoming more strained, ending in percussive chest beats. |
| **Hoot Series** | By any group member when separated from others, mostly while resting, foraging or pausing during travel. | Loud series of about 15 (3-44) short (0.17-0.22 s), largely tonal units, starting low-pitched and becoming more strained and prolonged; spectral energy higher in females than in the male. |
| **Hum** | While feeding, by all age-sex classes; rarely just before or after feeding, or during resting and travel. | Soft, prolonged (about 2 s), low-frequency sustained sound described as tonal, though measured noise content varies widely between callers. |
| **Roar** | By the adult male facing a threat, e.g. humans or conspecifics, followed by a lunge or bluff charge; also on sudden close contact or nearby loud noises, without attack. | Sudden, loud, low-pitched, harsh single burst of broadband noise (energy to about 8 kHz), 0.2-0.65 s, with sharp onset and offset; includes a less deep, more harmonic variant (main energy 1.5-2.4 kHz, up to 0.8 s). |
| **Scream** | During escalated within-group aggression and quarrels; also in alarming events such as nearby rockfalls, and in one population by females during and after copulation. | Very loud, shrill, high-pitched sounds (median energy about 1.6 kHz, usually below 3.5 kHz), up to about 2 s long, mostly noisy, repeated up to ten times. |
| **Sexual Whinny** | By the adult male during courtship shortly before copulation, directed at a specific sexually receptive female. | Soft, rapid train of staccato pulses (about 13 per second) lasting about 1-1.7 s, mostly noisy, with relatively high energy (median about 1.4 kHz). |
| **Sing** | Only during feeding, by immature individuals (infants and juveniles); not heard from adults in the studied group. | Soft series of short (about 0.4 s), mainly tonal notes of differing pitch in close succession, low-to-moderate in frequency (median energy about 330 Hz). |
| **Single Grunt** | Mostly during foraging, less often resting, travel and travel pauses; given by all age-sex classes. | Soft, low-pitched, single brief unit (mean about 0.5-0.8 s), predominantly noisy and often lacking clear harmonics, occasionally tonal. |
| **Whimper** | By infants seeking nipple contact or trying to nurse, usually close to the mother. | Soft, plaintive, prolonged (about 0.7 s), mainly tonal sound of moderately high pitch (median energy about 1.4 kHz). |
| **Whinny** | By the adult male, mainly during travel pauses and resting, often directed at a particular female; occasionally while foraging. | Soft, rapid train of staccato pulses (about 10 per second) lasting about 2-2.5 s, mostly noisy, with low spectral energy (median about 0.4 kHz). |

**Table S4:** Orangutan vocal repertoire (25 call types).

| **Call** | **Context of use** | **Acoustic form** |
|---|---|---|
| **Ahh Vocalisation** | Given during intense social play with other individuals, by immatures, younger adult males and mothers, always accompanying a relaxed open-mouth face. | Short (about 0.1 s), rasping voiced units repeated rhythmically in bouts, with an energy peak around 1 kHz (0.4-3 kHz); airflow direction undetermined. |
| **Ahoor Call** | Given only by adult males during intimidation displays and fights, mainly by the subordinate male in a fight. | A short inhaled gasp followed by an explosive exhaled tonal unit (0.1-0.5 s; energy peak about 390 Hz) that mainly rises in pitch; given singly or in bouts. |
| **Bared-Teeth Scream** | Given by individuals being attacked and bitten, lasting at least as long as the physical contact; in milder form by females during forced copulation. | One or several very loud, high-pitched, drawn-out hoarse cries, each of which may end in a choking sound, produced with the mouth wide open and teeth bared. |
| **Bark** | Given by adult males regularly during fights, and occasionally when suddenly startled, e.g. on hearing an unseen observer. | A single short (0.14-0.35 s), sharp, loud, noisy exhalation through an open mouth, produced without vocal-fold voicing; energy peak about 425 Hz. |
| **Complex Call** | Given by adult males and females during vigorous intimidation displays. | Long guttural strings with tonal and noisy portions (units about 0.5 s; peak about 375 Hz): short inhaled units alternate with low rolling series that lengthen and rise in pitch; also irregular bouts mixing both elements. |
| **Contact Uff** | Reported only in rehabilitant individuals during close ’touch and smell’ contact, when one individual brings its nose to a partner’s face. | Very soft, short, repeated expulsions of air through the nose, audible only at very close range; not accompanied by any particular facial expression. |
| **Crying And Screaming** | Given by frightened or hurt dependent young, especially when separated from their mother, and by females being attacked by males. | Loud, high-pitched tonal cries (fundamental peak about 2.2 kHz; 1.2-3.1 kHz) interspersed with cramped, choking inhalations, given with a wide-open mouth and teeth hardly exposed. |
| **Fast Long Call** | Given by highly disturbed fully mature adult males toward observers and other group members, mainly when on or near the ground (below 5 m). | Loud series of melodic tonal pulses (about 0.3 s each; peak about 320 Hz) rising steadily in pitch, alternating with or ending in short bubbling sounds; carries only to middle range. |
| **Fear Squeak** | Given by frightened immatures and, among adults, only by females during copulation, including harassed females during forced copulation. | Single short (about 0.1 s), sharp units combining a low-frequency tonal component (peak about 620 Hz) with a simultaneous noisy component at higher frequencies. |
| **Frustration Scream** | Given by infants in feeding situations when begging for food, and before suckling. | Long tonal notes (fundamental peak about 1.2 kHz; 0.7-1.7 kHz) broken by short staccato gasps, each ending with a rise in pitch. |
| **Gorkum** | Given by adolescents and adults of both sexes when disturbed or annoyed, during intimidation displays, and toward predators, dangerous animals or observers. | Middle-range bouts (about 0.9 s; 0.25-2.4 s; energy peak about 270 Hz) alternating short inhaled units with low rolling element series, emitted with a swollen throat pouch. |
| **Grumble** | Given mostly by fully mature adult males as the soft opening of loud long-distance calling bouts; also alone toward observers, in male confrontations and during copulation. | Soft, low (about 185 Hz), voiced staccato elements (about 0.045 s) repeated rapidly in exhaled strings about 1 s long, often without inhalation pauses; like a starting engine. |
| **Grumph** | Given by adolescents and adults of both sexes when disturbed or annoyed, toward predators, other dangerous animals or observers. | Short (about 0.2 s; 0.15-0.5 s), low (energy peak about 265 Hz), voiced inhaled sound, given singly or escalating into longer alternating bouts. |
| **Grunt** | Uncommon; given during play by younger adult males and by a nulliparous female with an immature, and by a younger adult male seeking to copulate. | A single soft, low (energy peak about 330 Hz), rasping sound about 0.15 s long, produced without vocal-fold voicing and never repeated in series. |
| **Kiss Squeak** | Given by all ages and both sexes when disturbed: toward observers, predators, other large animals such as snakes and sun bears, and other group members. | Sharp, brief (about 0.4 s), noisy, unvoiced sound made by sucking air through pursed, vibrating lips without hand or object; abrupt onset, broadband energy centred high (about 3.8 kHz). |
| **Kiss Squeak Hand** | Given in distress toward ground disturbances such as humans, snakes, sun bears or predator models, more often when the perceived threat is high. | Sharp, noisy, unvoiced inhaled lip sound (about 0.4 s) made with a hand before the lips; lower energy peak (about 2.3 kHz), extra resonance near 1.5 kHz, more spectral peaks. |
| **Kiss Squeak Leaves** | Given by highly distressed individuals in threat situations, notably by unhabituated individuals toward human observers. | Sharp, noisy, unvoiced inhaled lip sound (about 0.4 s) made through stripped leaves held to the mouth; lowest energy of the variants (peak about 2 kHz, down to 170 Hz). |
| **Long Call** | Given by fully mature adult males spontaneously, including at or near the night nest, and in response to other males’ calls, nearby tree falls or other disturbance. | Very loud series of booming tonal pulses (about 0.75 s; peak about 360 Hz), rising then falling in pitch, onsets about 1.7 s apart; optional soft rumbling start, bubbling tail. |
| **Lork Call** | Rare; given by adult females and younger adult males toward other group members and predators, and as single units when disturbed or annoyed. | Loud series of long (about 1 s), noisy tonal pulses (peak about 315 Hz) that rise in pitch, audible over hundreds of metres; airflow direction disputed. |
| **Mating Squeals** | Given by adult females during copulation; some females call habitually while others never do. | High-pitched, exhaled tonal cries (about 0.15 s; peak about 1.6 kHz) repeated rhythmically for several minutes. |
| **Play Ooh** | Given by immatures during play: in recent recordings only during solitary play, in earlier reports during intense play with others. | Rapid series of usually more than three short (about 0.1 s), low (peak about 340 Hz) exhaled tonal units about 0.1 s apart, with slightly protruded lips. |
| **Roar** | Documented twice, from subordinate mothers fighting another mother, given before and more intensely during physical contact. | Loud, exhaled, voiced units about 0.5 s long (0.31-0.63 s) with a widely variable energy peak (about 900 Hz; 345-1809 Hz). |
| **Rolling Call** | Given by adult males and females during intimidation displays, and by adult females toward predators, including predator models. | Short strings (about 0.3 s; 0.13-0.73 s) of very brief (about 0.03 s), low, rumbling voiced elements with energy around 240 Hz. |
| **Soft Hoot/Whimper** | Given mostly by frightened infants, especially when separated from their mother or otherwise stressed, and when begging for food. | Soft, exhaled, nagging tonal sounds made with pouted lips (fundamental peak about 1.8 kHz; 0.8-3.3 kHz), ranging from short units to drawn-out notes. |
| **Throatscrape** | Given mainly by mothers just before collecting their infant, often after it has called in distress; also after breaking branches and near higher-ranking individuals. | Soft, brief scraping sound (about 0.075 s; energy peak about 600 Hz) of 1-13 glottal pulses, often given two or three times in quick succession. |

### A.1 Differences between published repertoires

We anchored each species in one published repertoire (Section 4.1), but other published repertoires of the same species use different names and split and lump calls differently. We give a few examples here, without aiming to be exhaustive. Because our comparison rests on descriptions of context and acoustic form rather than on call names, differences in naming matter little to the results; differences in how calls are split or lumped can, and they explain, for instance, why bonobo *High Hoot* and *Scream* each appear in two rows of Table 1 (Section 2.6).

Disagreement is best documented for bonobos and chimpanzees, whose repertoires have been described by several research groups at different sites. Bonobo repertoires and call classifications (de Waal, 1988; Hohmann and Fruth, 1994; Bermejo and Omedes, 1999; Keenan et al., 2020; Wegdell et al., 2025) differ in both names and boundaries: Wegdell et al. (2025), for instance, merge barks, scream barks, wieew barks and soft barks with the long-distance high hoot into a single *High Hoot*, whereas de Waal (1988) and Keenan et al. (2020) keep several of these apart. Descriptions of the chimpanzee repertoire range from early field and acoustic accounts (Marler, 1976; Marler and Tenaza, 1977; Goodall, 1986) to acoustic studies of particular call types (Marler and Hobbett, 1975; Crockford and Boesch, 2003) and broader reviews (Slocombe and Zuberbühler, 2010; Crockford, 2019), and some split graded grunts and hoos into variants named after their context of use (e.g., food grunt, nest grunt, travel hoo; Goodall, 1986; Crockford, 2019). Gorilla (Fossey, 1972; Harcourt et al., 1993; Salmi et al., 2013; Hedwig et al., 2014) and orangutan repertoires and call studies (MacKinnon, 1974; Hardus et al., 2009a) differ mainly between populations and species, and probably also in research effort and acoustic method: western gorillas share the call types described for mountain gorillas but add a sexual whinny (Salmi et al., 2013), and some orangutan calls are specific to particular populations or used differently between them (Hardus et al., 2009a; Wich et al., 2012; Lameira et al., 2013). Across species, classifications also differ in how they treat nonlinear phenomena, which vary with the caller’s emotional state (Fournier et al., 2025; Massenet et al., 2025): some studies exclude the calls richest in them (Keenan et al., 2020), and calls given at different levels of arousal may be classed as different types, as along the graded bonobo series from high hoots to peeps (Keenan et al., 2020).

## B Acoustic scores agree with recordings

To test whether acoustic descriptions are a reliable proxy for how calls sound, we compared them with recordings of the same calls: 239 published clips of the 41 bonobo, chimpanzee and gorilla calls for which we had at least two recordings, cut from 228 recordings (Section 4.8). Each clip was embedded with five pretrained audio models, chosen before seeing their results: Whisper, trained on human speech (Radford et al., 2023), and four models trained on animal sounds, the audio encoder of NatureLM-audio (Robinson et al., 2025), Perch 2.0 (van Merriënboer et al., 2025), BirdNET (Kahl et al., 2021) and BioLingual (Robinson et al., 2024). For each model, a call’s embedding is the mean over its clips and the similarity of two calls is the cosine of their embeddings.

To compare the agents with the audio models on equal terms, we compared each with the average of four audio models: each model with the average of the other four, and the agents’ scores with each group of four models in turn, using separate halves of each call’s recordings for a model and its reference. The agents’ scores agree with the average of the audio models at *ρ* = .34 (*p ≤* .001; Figure S2), and most clearly where our analyses rely on them: 74% of the pairs they score 4 or more are among the quarter of pairs that sound most alike, against 25% by chance. Each audio model agrees with the average of the other four at *ρ* = .54, so the agents reach about two thirds of the agreement between audio models without access to the recordings. This proportion is conservative, since the agreement between models is inflated by what recordings of the same call share beyond the call itself, such as the individual, the session and the background noise.

**Figure S2:**
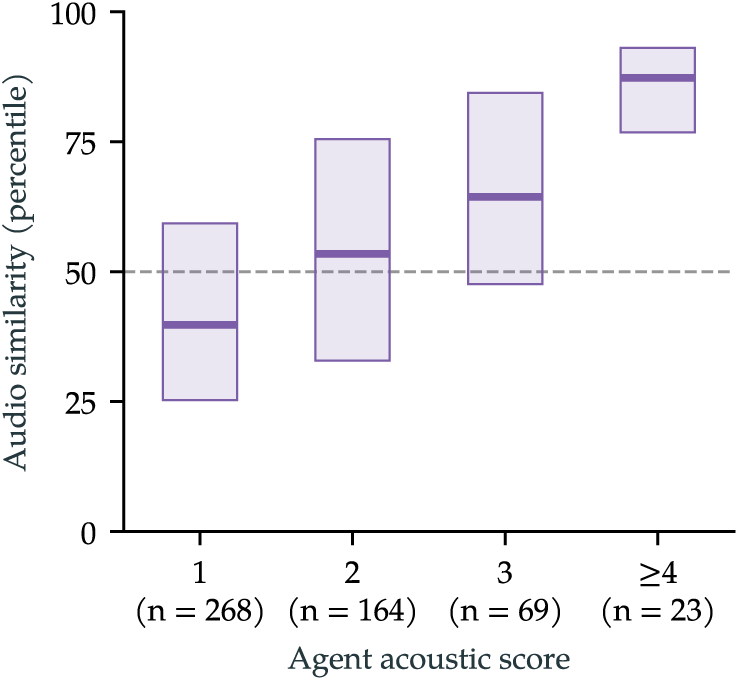
Calls the agents score as alike in acoustic form also sound alike. Audio similarity of cross-species call pairs (percentile) by the agents’ acoustic score; boxes, interquartile range; thick line, median; dashed line, chance.

## C Similarity matrices, correlations and per-species enrichment

Figure S3 shows the full context and acoustic similarity matrices on which all analyses rest. Tables S5a and S5b give the correlation between context and acoustic similarity over call pairs, within and across species. Figure S4 breaks the enrichment of Figure 3c down by species and species pair: pairs scoring above 3 on both dimensions exceed chance within every species and across every pair.

**Table S5:** Context and acoustic similarity are positively correlated within and across species. Pearson correlation over call pairs, within species (a) and across species (b).

| **(a)** Within species. |  |  |  | **(b)** Across species. |  |  |  |
| Species | *r* | *p*-value | *n* | Species pair | *r* | *p*-value | *n* |
|---|---|---|---|---|---|---|---|
| **All** | **.188** | **<.001** | **814** | **All** | **.158** | **<.001** | **2346** |
| Bonobo | .131 | .238 | 78 | Bonobo–Chimpanzee | .122 | .031 | 325 |
| Chimpanzee | .138 | .021 | 300 | Bonobo–Gorilla | .116 | .086 | 221 |
| Gorilla | .341 | <.001 | 136 | Chimpanzee–Gorilla | .218 | <.001 | 425 |
| Orangutan | .220 | .002 | 300 | Bonobo–Orangutan | .142 | .009 | 325 |
|  |  |  |  | Chimpanzee–Orangutan | .117 | .006 | 625 |
|  |  |  |  | Gorilla–Orangutan | .228 | <.001 | 425 |

**Figure S3:**
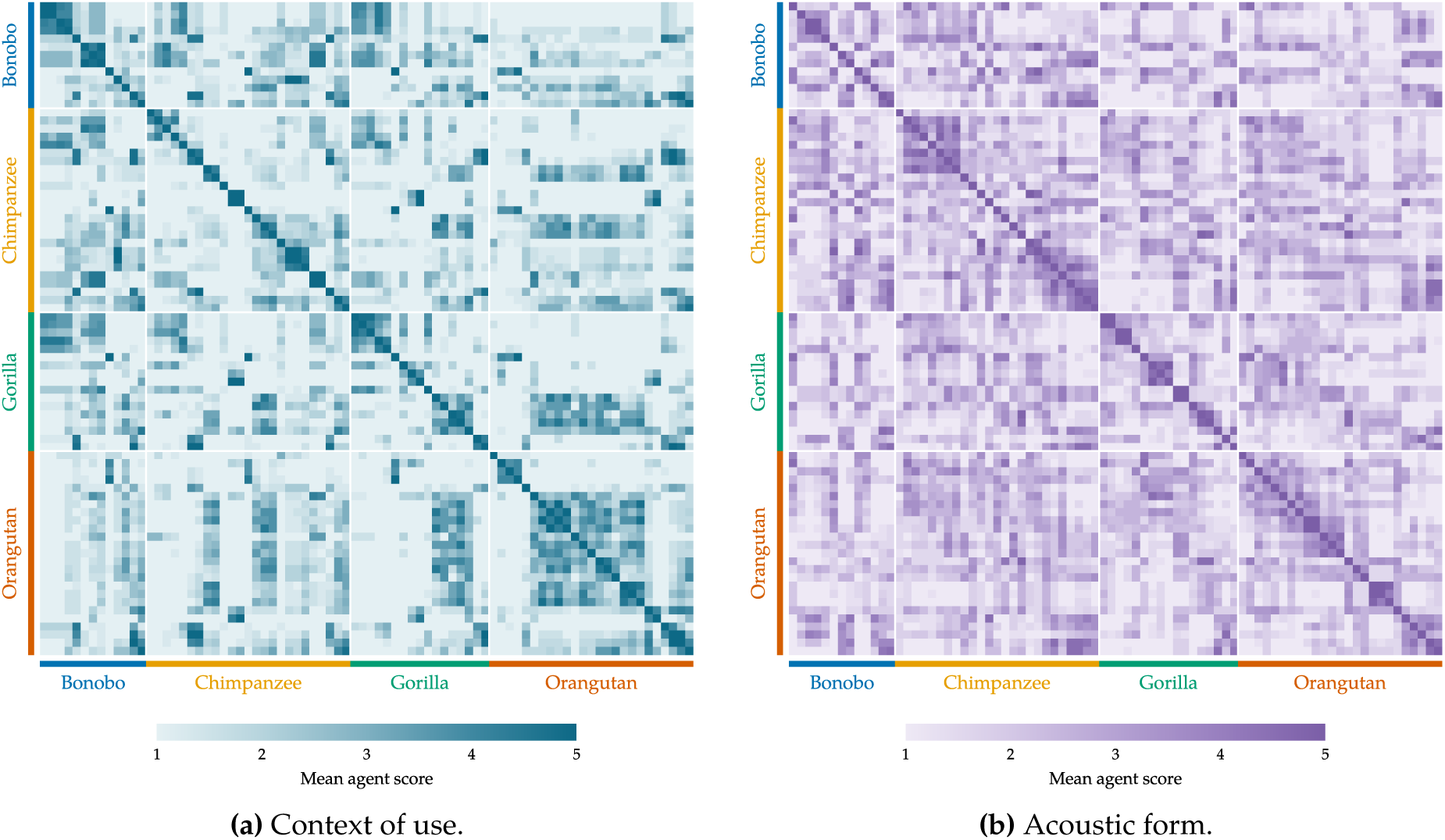
Mean agent similarity score of every pair of calls (1–5), for context of use (a) and acoustic form (b). Calls are ordered within each species by clustering, for display only.

**Figure S4:**
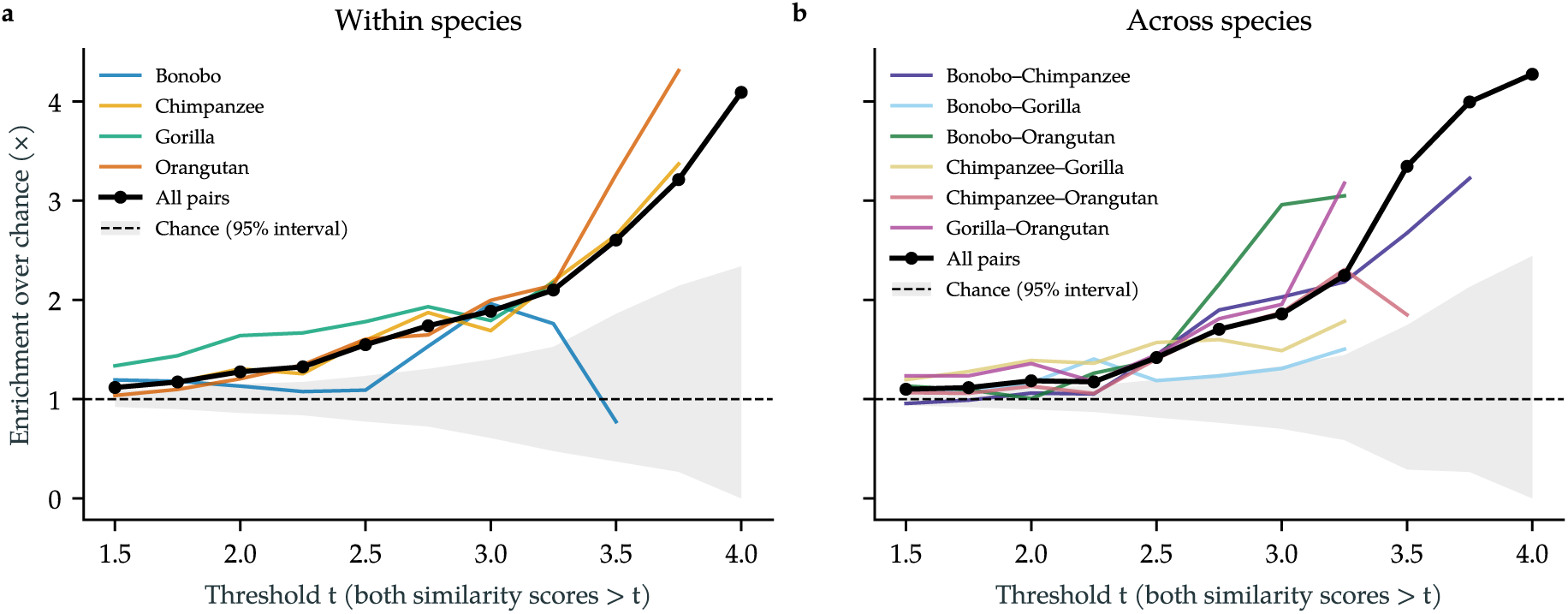
True friends exceed chance above 3 on both dimensions within every species and across every species pair. Pairs scoring above a similarity threshold *t* on both dimensions, relative to chance, within (a) and across (b) species; thin lines, each species or species pair; black, all pairs; grey band, chance (95% interval).

## D Open language models reproduce the results

To test whether the results depend on the agents, three small open language models, Gemma 4 E4B and 12B (Gemma Team, 2026) and Qwen3-8B (Yang et al., 2025), scored all 3,160 pairs of calls on both dimensions. Each model saw one pair at a time, with the agents’ instructions; a pair’s score is the expected rating under the model’s probabilities for 1 to 5, averaged over both orders of the pair. Because the models use the scale differently, thresholds were applied after mapping each model’s scores onto the agents’ score distribution by rank. Table S6 compares the results with those of the agents.

**Table S6:** Small open models reproduce the main results. Agreement (Spearman *ρ*) with the agents over all pairs and with the expert’s 100 blind pairs, for context (C) and acoustic form (A); excess over chance of true friends across species, above 3 and 4 on both dimensions (*p ≤* .03); and rows of Table 1 more similar than random rows (*p <* .005).

| Scores from | *ρ* agents (C / A) | *ρ* expert (C / A) | True friends (>3 / >4) | Table 1 rows |
|---|---|---|---|---|
| Agents (paper) | – | .85 / .78 | 1.9 / 4.3 | 9/9 |
| Gemma 4 E4B | .79 / .81 | .82 / .77 | 1.9 / 3.3 | 9/9 |
| Gemma 4 12B | .82 / .82 | .83 / .80 | 2.0 / 2.9 | 9/9 |
| Qwen3-8B | .73 / .76 | .83 / .78 | 1.8 / 4.9 | 9/9 |

## E Agent instructions and validation categories

Figure S5 gives the style guide for the descriptions, Figures S6 and S7 the instructions to the agents for similarity scoring and keyword annotation, and Table S7 the categories used in description validation.

**Figure S5:**
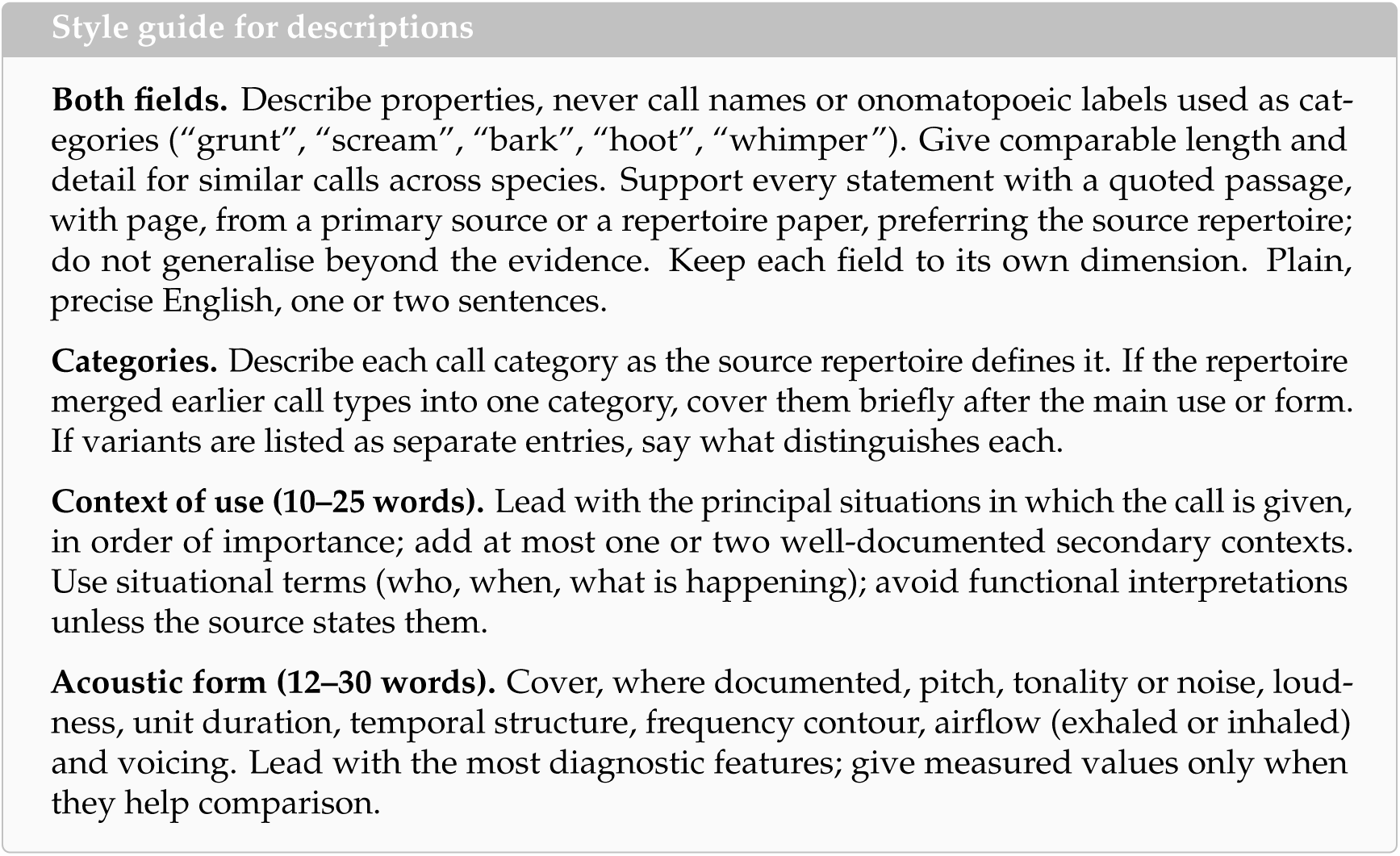
Style guide given to the description agent (condensed; output-format instructions omitted).

**Figure S6:**
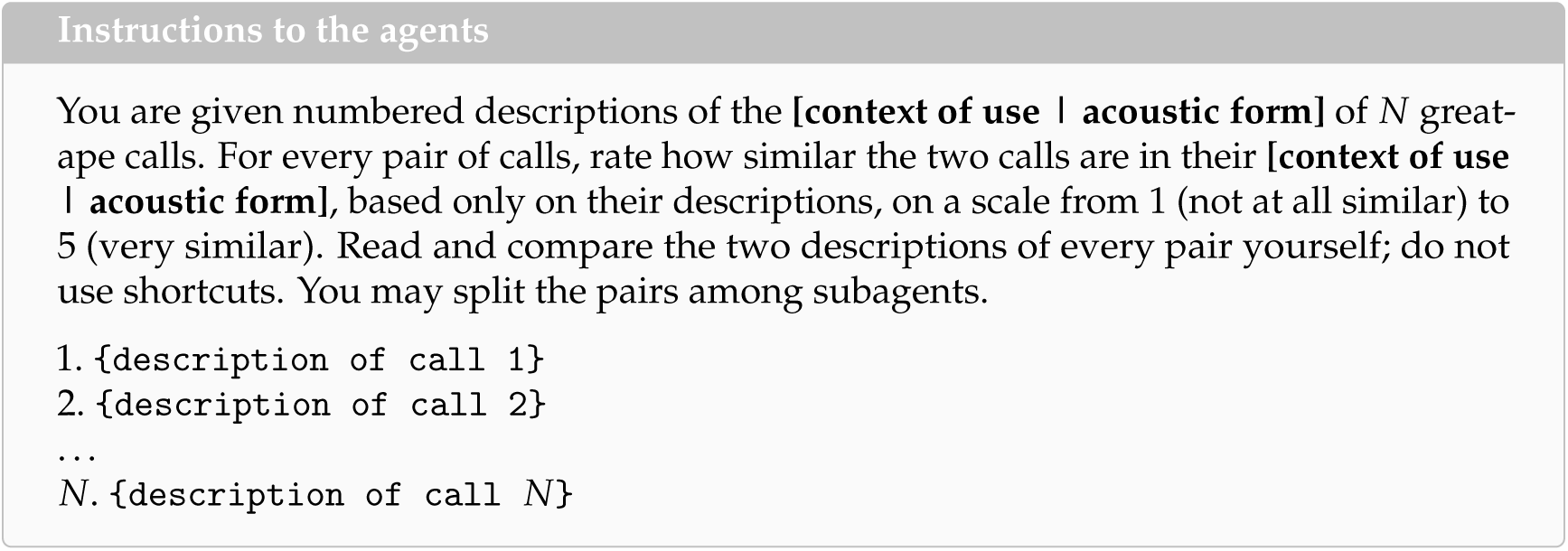
Instructions given to each agent. The bracketed alternative selects the dimension, and the list contains the *N* descriptions for that dimension.

**Figure S7:**
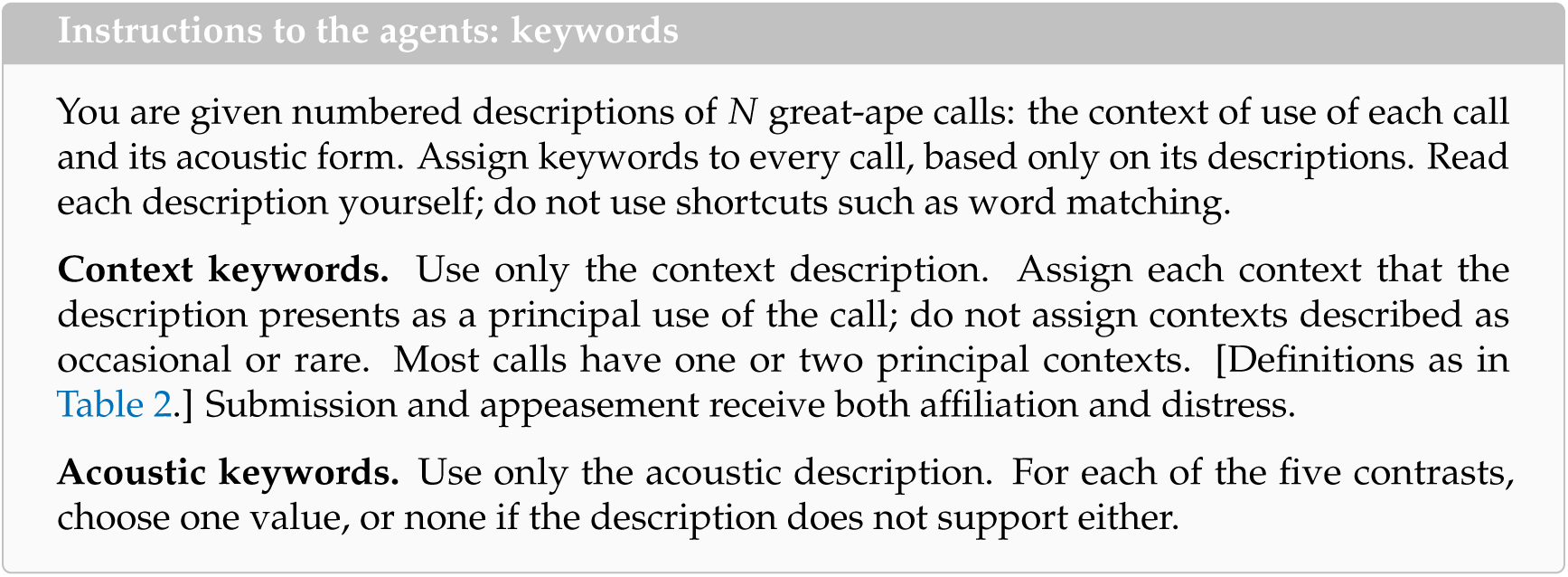
Instructions given to each agent for keyword assignment. Output-format instructions are omitted.

**Table S7:** Categories for description validation.

| Category | Meaning |
|---|---|
| Accept | No substantive error or important omission; additional information is supported; wording changes alone do not count as revisions. |
| Minor revision | A secondary detail needs correction or addition; the call and its main use are still conveyed correctly. |
| Major revision | A defining property (main context of use or core acoustic character) is wrong or missing. |
| Replace | The description fundamentally misrepresents the call. |

## Notes

https://apecalls.pages.dev

### Competing Interest Statement

The authors have declared no competing interest.

